# Complex interactive effects of heat and hypoxia across life stages in a reef-building coral

**DOI:** 10.64898/2026.12.06.771717

**Authors:** Benjamin H. Glass, Cassady L. Dougan, L. Jay Houk, Roger M. Wilder, James Schipfer, Tuyen Pham, Tyler Cyronak, Thomas D. Gilmore, Valerie J. Paul, Sarah W. Davies

**Affiliations:** Department of Biology, Boston University, Boston, MA 02215, USA; Smithsonian Marine Station, Fort Pierce, FL 34949, USA; Department of Biological Sciences, Texas Tech University, Lubbock, TX 79409, USA; School of Earth, Environment and Sustainability, Georgia Southern University, Savannah, GA 31419, USA

**Keywords:** coral reefs, ocean warming, ocean deoxygenation, physiology, gene expression, microbiome, life history

## Abstract

Ocean warming and deoxygenation increasingly expose marine organisms to combined heat and hypoxia, yet effects of interactive stressors can be difficult to predict from single-stressor exposures. Here, our experiments address three questions: 1) how do heat and hypoxia interact to impact a reef-building coral, 2) do these impacts differ between life stages with distinct physiology and ecology, and 3) do host-associated microbial communities shape these responses? We exposed larvae and adults of the coral *Porites astreoides* to heat and hypoxia in a fully factorial mesocosm experiment and characterized coral and algal symbiont physiology, gene expression, and bacterial microbiomes. Hypoxia alone was the dominant stressor for larvae, whereas heat drove adult outcomes regardless of oxygen levels. Larvae exposed to hypoxia alone experienced metabolic limitation, and heat alone led to decreases in larval microbiome diversity. These treatments also led to negative carryover effects on recruit physiology including reduced biomass and symbiont densities. By contrast, adults experienced metabolic depression under heat resulting from the breakdown of symbiotic nutrient exchange. Unexpectedly, combined heat and hypoxia had largely neutral or antagonistic effects across life stages, sometimes leading to improved performance by lessening or reversing negative impacts observed following single-stressor exposures. Gene expression profiles indicated that combined heat and hypoxia altered regulation of metabolism and protein turnover in larvae, whereas adults displayed differences in tissue growth and remodeling. Interestingly, animals of both life stages upregulated genes related to ciliary function only under combined heat and hypoxia, which we hypothesize contributed to neutral and antagonistic effects of these stressors by modifying tissue boundary layer dynamics. Together, these findings demonstrate that impacts of exposure to multiple stressors can be both difficult to predict and variable across life stages, thus emphasizing a need for caution when making assumptions about outcomes for species in changing multivariate environments.

## Introduction

Human activities are changing multivariate environmental conditions across global ecosystems, which presents organisms with the challenge of adapting to multiple stressors (Boyd et al., 2015; Todgham & Stillman, 2013). Yet, most predictions of organismal responses to climate change are based on evidence from single-stressor exposures (Rodgers & Gomez Isaza, 2023; Todgham & Stillman, 2013), which can be inconsistent with real-world scenarios due to interactive multistressor effects (Côté et al., 2016; Piggott et al., 2015). For example, ocean warming and deoxygenation are coupled processes that expose marine organisms to combined heat and hypoxic stress (Breitburg et al., 2018; Rose et al., 2024). These stressors are predicted to have interactive negative effects on aerobic organisms because heat drives increases in cellular metabolic demand while hypoxia limits energy production through aerobic respiration. However, some species display surprising neutral or antagonistic effects of exposure to combined heat and hypoxia that are contrary to physiological expectations (e.g., see Rodgers & Gomez Isaza, 2023; Zhou et al., 2026). This variability in outcomes following exposure to combined stressors may reflect species-specific physiological and molecular adaptations, yet these mechanisms are unexplored in most taxa.

Organisms of a single species can also display variation in stress-tolerance across life stages. For example, marine larvae are often more vulnerable to abiotic stressors as compared to adult conspecifics (Przeslawski et al., 2015), and early-life stress exposure can lead to long-term (i.e., carryover) effects on performance (Leung & McAfee, 2020). However, ontogenetic variation in stress-tolerance and carryover effects following exposure are poorly characterized with respect to multistressor scenarios. Similarly, host-associated microbial communities can substantially influence holobiont (i.e., a host organism and its associated microbes together) outcomes under environmental stress, yet effects of combined stressors on holobiont communities are in need of additional exploration.

It is critical to better understand how multiple stressors influence marine invertebrates, as these taxa are facing dramatic population declines due to rapid changes in multiple environment conditions (e.g., temperature and dissolved oxygen [DO]; Byrne et al., 2020; Przeslawski et al., 2015). Reef-building corals are important taxa in which to address these questions for several reasons. First, the distinct physiological and ecological functions of pelagic coral larvae compared to benthic recruits and adults make corals useful species in which to explore the mechanisms underlying ontogenic variation in stress tolerance. Second, corals associate with a complex community of microbes including endosymbiotic algae (family Symbiodiniaceae; hereafter, “symbionts”) and diverse bacterial microbiomes that may play a role in stress responses (van Oppen & Blackall, 2019; Voolstra et al., 2024). Third, corals provide valuable ecosystem services and functions (Torda et al., 2017; Woodhead et al., 2019), and are among the most threatened marine species under climate change (Obura et al., 2026). In particular, ocean warming and deoxygenation are dominant drivers of coral bleaching (i.e., symbiont loss) and mortality (Hughes et al., 2020; Hughes et al., 2017; Sampaio et al., 2021). Therefore, understanding how heat and hypoxia interact to influence corals will inform us about the biology underlying multistressor impacts and better equip us to address coral reef decline.

Here, we investigated these questions using the widespread Caribbean reef-building coral *Porites astreoides*. Adult *P. astreoides* colonies are hermaphroditic brooders that release fully formed larvae (planulae), which inherit symbionts from the maternal colony (Chornesky & Peters, 1987; Goodbody-Gringley et al., 2018). Larvae are ciliated and probe reef substrate to locate settlement habitat, upon which they undergo metamorphosis to form benthic recruits (Chornesky & Peters, 1987; Goodbody-Gringley et al., 2018; Walker et al., 2019). Previous investigations have shown that heat and hypoxia in isolation can impact physiology and microbial associations in *P. astreoides* larvae (Glass & Barott, 2025b; Olsen et al., 2015; Ross et al., 2013), recruits (Ritson-Williams et al., 2016; Ruggeri et al., 2023), and adults (Bove et al., 2022; Johnson et al., 2026; Mallon et al., 2025; Sharp et al., 2012). Further, in agreement with physiological expectations, a recent investigation found that exposure to combined heat and hypoxia can have additive and synergistic negative effects on *P. astreoides* (Johnson et al., 2026). Nevertheless, these findings were restricted to adult corals exposed to constant hypoxia, which is rare in reef environments as compared to cyclical nighttime hypoxia with daytime normoxia (Cyronak et al., 2020; Pezner et al., 2023). Therefore, additional investigations across life stages and biological scales using a more natural exposure regime are needed.

We performed a mesocosm experiment in which larvae and adults of *P. astreoides* were exposed to heat and hypoxia (the latter here defined as seawater DO ≤ 2 mg L^-1^; see also Pezner et al., 2023 and Rosenberg, 1980 for definitional considerations) in isolation and in combination, with outcomes characterized during these life stages and in recruits following settlement under ambient conditions. We integrated data across host and symbiont physiology, gene expression, and microbiomes to provide a comprehensive picture of how heat and hypoxia can influence holobiont structure and function. Results offer insights into the interactive effects of heat and hypoxia in a widespread reef-building coral across multiple life history stages, highlight the value of multifactorial mesocosm experiments, and underscore the need to limit further ocean warming and deoxygenation for the persistence of coral reef ecosystems.

## Materials and methods

Full details regarding materials and methods are present in the supporting information.

### Collection of larvae and adults

Larvae of *P. astreoides* were collected upon natural release by adult colonies (N = 15; surface area = ∼120–300 cm^2^) originating from Big Pine Ledges Reef, FL, USA (24.553450, - 81.378850). Colonies were collected via SCUBA and maintained in an in-water nursery under ambient conditions for 12 days prior to larval collection over two nights (13 and 14 May 2026) in accordance with established methods (Fig. S1A–B; Goodbody-Gringley et al., 2018; Kuffner et al., 2006). Larvae were pooled across parental colonies for use in experiments. Colonies from which larvae were collected were later returned to the reef.

Permit limitations precluded performing experiments using the same adults from which larvae were collected. Accordingly, a separate set of adult colonies (N = 12; surface area = ∼160–400 cm^2^) originally collected at Spanish Harbor Bridge, Big Pine Key, FL, USA (24.649000, -81.320167) in June 2025 were received from the Florida Keys National Marine Sanctuary in-water nursery. On 15 May 2026, these colonies were transported to the Smithsonian Marine Station (SMS; Fort Pierce, FL, USA), where they were maintained in an indoor holding tank that was held at ∼27.5–28°C, normoxic, and illuminated on a 12-h:12-h day:night cycle (maximum photosynthetically active radiation [PAR] = ∼200 µmol photons m^-2^ sec^-1^). After 5 days, a diamond band saw (Gryphon) was used to section each colony into 8 fragments (surface area = ∼20–55 cm^2^; Fig. S1C), which were then given 8 recovery days.

### Setup and monitoring of aquarium mesocosm system

Mesocosm experiments were set up at SMS as previously described (Johnson et al., 2021; Mallon et al., 2023, 2025; Swaminathan et al., 2024), with a few modifications. Briefly, the system consisted of 12 independent tanks (capacity = 40 L), of which 3 tanks were assigned to each of the 4 treatment groups: ambient, heat, hypoxia, and combined heat and hypoxia (H+H; Fig. S1D). Each tank had the following equipment: an aquarium pump (30 W), by which filtered (0.5 µm followed by 0.2 µm) seawater was constantly recirculated (flow rate = ∼650 L h^-1^) via plastic tubing (diameter = 3 cm) through a combined heater-chiller (Aqua Logic); temperature (Neptune Systems), DO (OxyGuard), and pH (Neptune Systems) probes connected through a series of controller modules to an A3 Apex Pro Controller (Neptune Systems); air stone disks (diameter = ∼3.81 cm) connected via plastic tubing (diameter = 1 cm) through electronic solenoid valves (powered by Apex Energy Bars; Neptune Systems) to cylinders containing gasses (N_2_ and CO_2_; for hypoxic treatments) or a pressurized air source (for normoxic treatments); and an LED light (AquaIllumination, PAR = ∼200 µmol photons m^-2^ sec^-1^, illuminated 9am–9pm; Fig. S1E).

Mesocosm experiments were performed over 30 days. A handheld probe (YSI ProQuatro; calibrated every 2–3 days according to the manufacturer’s instructions) was used every 2–3 days to verify tank probe readings and to monitor drift in order to determine when calibrations were needed. Temperature, DO, and pH probes were regularly calibrated and showed high agreement with the handheld probe (±0.1°C, 0.2 mg DO L^-1^, and 0.02 units, respectively). pH probes were calibrated using total scale buffers at pH = 7 and 10. Tanks were topped off with fresh water purified via reverse osmosis (RO) every 3–4 days to maintain salinity between ∼34.5–36.5 ppm. Cylinders containing gasses (N_2_ and CO_2_) were replaced every 2–3 days. The Apex data logging interval was set to 1 and 15 min for the larval and adult experiments, respectively.

### Larval treatment exposures, settlement, and sampling of larvae and recruits

Groups of 120–200 larvae were transferred to each of 48 plastic chambers with mesh ends (pore size = 180 µm; Fig. S1F), which were then placed in randomly selected tanks (N = 4 chambers per tank with a total of ∼1680 larvae per treatment). This was considered the start of the experimental period on day 1 (Fig. 1A–B). After 4 h, the temperature in the heat and H+H treatment tanks was raised to 30.5°C (i.e., ambient +3°C). After an additional 1 h, an Apex program was activated to deoxygenate the hypoxia and H+H treatment tanks to a target DO level of 2 mg L^-1^. Deoxygenation was achieved by bubbling N_2_ into tanks through the electronic solenoid valves under control of the DO probes. Since bubbling of N_2_ excludes both O_2_ and CO_2_, valves on the CO_2_ lines under control of the pH probes were programmed to maintain the pH within a target range of 7.95–8.15 (Fig. S2A). Air was bubbled into the tanks for the ambient and heat treatments as a methodological control.

**Figure 1.**
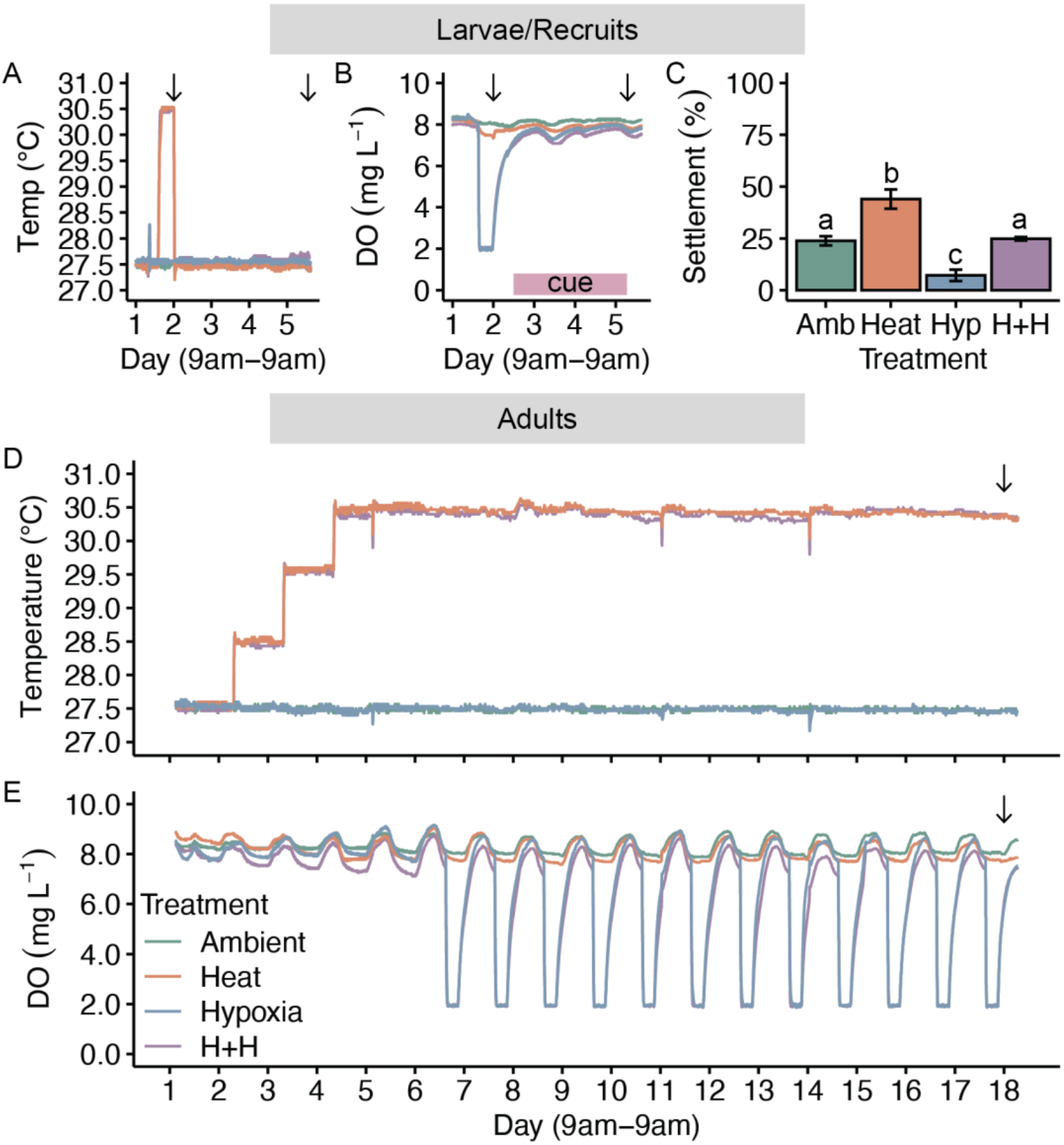
Experimental timelines, temperature and dissolved oxygen conditions, and larval settlement by treatment. A) Temperature (Temp; °C) and B) dissolved oxygen (DO; mg L^-1^) in the tanks during the experiment involving larvae and recruits. Measurements were collected every minute and averaged across tanks for each treatment (N = 3 tanks per treatment). The pink box labelled with “cue” indicates the time during which larvae were exposed to settlement cue, and the arrows indicate the timing of sampling for larvae and then recruits. C) Settlement rates (%; means ± SEM) by treatment (Amb = ambient, Heat = heat, Hyp = hypoxia, and H+H = combined heat and hypoxia; N = 6 groups totaling 720 larvae per treatment), with lowercase letters indicating significance of pairwise comparisons of estimated marginal means between treatments in compact letter display format. D) Temperature (°C) and E) DO (mg L^-1^) for the adult experiment. Measurements were collected every 15 min and averaged across tanks for each treatment (N = 3 tanks per treatment). Arrows indicate the timing of destructive sampling. The x-axis in panel E applies to panels in both D and E, and the legend in panel E applies to all panels.

After an additional 6 h (Fig. 1A–B), larvae were sampled from each of two randomly selected chambers per tank. One group of 30 larvae per chamber was preserved in 100% ethanol for later molecular analyses, and an additional group of 30 larvae per chamber in 500 µL of seawater was frozen for later physiological analyses. Molecular and physiological samples were stored at -80°C. Sampling occurred over a total of ∼90 min, and this is an important limitation to consider in interpretation of the results; however, all larvae used for settlement and later sampled as recruits were sourced from the chambers remaining following larval sampling and were therefore present in the tanks for equal durations.

Approximately 1.5 h after larval sampling, all tanks were returned to ambient conditions, and settlement assays were initiated after an additional 6 h (Fig. 1A–B). For settlement, 2 groups of 120 larvae per tank (N = 720 larvae per treatment) were transferred to new chambers with settlement tiles, which had been preconditioned for 9 days in the Smithsonian Marine Ecosystems Exhibit coral reef tank at the St. Lucie County Aquarium (Fort Pierce, FL, USA), which contained organisms typically found on Caribbean coral reefs. After 66 h with the tiles under ambient conditions, settlement was scored by counting the number of recruits that were fully metamorphosed and securely attached to the tiles (Fig. 1C). After counting, 2 groups of 10–20 recruits per tank (N = 60–120 recruits per treatment) were sampled for physiology in 500 µL of seawater, and samples were stored at -80°C. Numbers of recruits were insufficient to collect samples for molecular analyses at this life stage.

### Adult experiment and sampling

For each adult colony (N = 12), 2 of the 8 fragments were randomly assigned to one tank per treatment (Fig. S1E), with one fragment later used for physiological analyses and the other for molecular analyses. For each pair, the fragment for physiological analyses was weighed underwater (i.e., buoyant weight; Spencer Davies, 1989), and then both fragments were photographed with a color standard and placed in the tanks (Fig. S1E). At the start of the experiment on day 1 (Fig. 1D–E), one seawater sample per tank (N = 3 samples per treatment) was collected for later determination of total alkalinity (TA) by filtering (0.22 µm) 40 mL of seawater per tank into pre-rinsed 50-mL conical tubes, which were then stored at 4°C.

The remainder of the adult experiment took place in two phases: a heat ramp phase (4 days; increase of 1°C per day to 30.5°C) and a nightly deoxygenation phase (13 days/12 nights; decrease to 2 mg DO L^-1^ from 12am–6am each night; Fig. 1D–E). Every 2–5 days, measurements were performed on fragments designated for physiological analyses (N = 12 per treatment) to quantify the maximum dark-adapted quantum efficiency of photosystem II (F_v_/F_m_) using a pulse-amplitude modulated fluorometer (Diving PAM II, Heinz Walz; Fig. S3A). After 18 days (Fig. 1D–E), each pair of fragments was photographed with a color standard, and the same fragment for which a buoyant weight was measured at the beginning of the experiment was again weighed. Next, the fragments for physiological analyses were placed in plastic sampling bags, and several tissue clips were taken from the fragments for molecular analyses and preserved in 100% ethanol. After all coral samples were stored at -80°C, an additional set of seawater samples (N = 3 per treatment) were collected as described for later TA analysis.

### Quantification of total alkalinity

Total alkalinity was determined by Gran titration using a Metrohm 888 Titrando automated titrator and Ecotrode Plus pH probe. The 0.01 M HCl titrant was standardized against certified reference material (CRM) obtained from the laboratory of Andrew Dickson (Scripps Institution of Oceanography, San Diego, CA, USA). Analytical error was estimated to be 0.3% based on replicate measurements (N = 5) of the CRM. A difference in alkalinity between the start and end of the experiment (i.e., alkalinity consumed) was calculated for each tank (Fig. S3B).

### Quantification of physiological metrics

Larvae and recruit samples were processed to quantify physiological metrics according to previously established methods for this species (Glass & Barott, 2025b). Briefly, coral tissue in each sample was lysed via addition of a 2x Tris-NaCl-EDTA lysis buffer and shearing with a 30 G needle, followed by the separation of host and symbiont material via centrifugation (3000 x *g* for 1 min at 4°C). Protein concentrations (a proxy for biomass) of the coral lysates (N = 6 samples per treatment per life stage) were quantified in triplicate via spectroscopy using a Bradford assay with a bovine serum albumin (BSA) standard curve (0–2000 µg/mL). Algal symbionts were washed in phosphate-buffered saline (PBS) and an automated cell counter (Countess™ 3, Thermo Fisher Scientific) measured the symbiont density (N = 6 samples per treatment per life stage), with counts performed in duplicate and averaged for each sample. The remaining symbionts were used for quantification of chlorophyll (*a* and *c*_2_), which was extracted using 100% acetone and quantified via spectroscopy (N = 6 samples per treatment per life stage), with samples analyzed in triplicate and averaged according to previously established methods for coral symbionts (Asner et al., 2024). Protein concentrations were converted to µg per larva/recruit, symbiont density to cells per µg protein, and chlorophyll to pg per symbiont cell, with values rounded to maintain appropriate numbers of significant figures.

Physiological metrics were quantified in adult samples (N = 12 per treatment) as described for larvae and recruits, with host and symbiont tissue fractions generated via airbrushing using 40 mL of ice-cold PBS followed by centrifugation (3000 x *g* for 5 min). Chlorophyll concentrations were converted to pg per symbiont cell, and protein and symbiont density were normalized to fragment surface area as determined via wax dipping (Veal et al., 2010), with wooden dowels used to generate a standard curve (10–75 cm^2^). Images were used to quantify red channel intensity (a proxy for bleaching) as described (Hackerott et al., 2025).

### Profiling of Symbiodiniaceae and bacterial communities

Symbiodiniaceae and bacterial communities of larvae (N = 6 samples totaling 180 larvae per treatment) and adults (N = 12 per treatment) were characterized by amplicon sequencing of the ITS2 region of the Symbiodiniaceae ribosomal DNA and V4 region of the bacterial 16S rRNA gene, respectively. Following DNA extraction (using an RNAqueous™-Micro kit [Thermo Fisher Scientific] for larvae and phenol-chloroform-isoamyl alcohol [25:24:1 v/v] phase separation for adults), a series of polymerase chain reactions (PCRs) were performed using previously established primers (ITS2 = SYMVAR primers [Hume et al., 2013]; 16S = 515F and 806R primers [Apprill et al., 2015]) to amplify and barcode the target genes (see Table S1 for PCR profiles). Pooled libraries were sequenced on the MiSeq i100 platform (Illumina) generating 300-bp paired-end reads at the Tufts University Genomics Core Facility.

### Gene expression profiling

Gene expression of pooled larvae (N = 6 libraries totaling 180 larvae per treatment) and adults (N = 4 per tank totaling 12 per treatment) was profiled via a tag-based RNA sequencing protocol (Lohman et al., 2016; Meyer et al., 2011). Total RNA was extracted using RNAqueous™ kits (Micro kit for larval samples; Thermo Fisher Scientific), treated with DNase, and sent to the University of Texas at Austin’s Genomic Sequencing and Analysis Facility for library preparation and sequencing on the NovaSeq 6000 platform (Illumina) generating 100-bp single-end reads.

### Data processing and statistical analysis

Raw ITS2 and 16S amplicon sequencing reads were processed as previously described (Glass, Aichelman, et al., 2026). Briefly, following demultiplexing, FASTQ files with ITS2 reads were submitted to the *SymPortal* online portal (Hume et al., 2019), while 16S reads were trimmed to remove primer sequences using *cutadapt* v4.1 (Martin, 2011) before the *DADA2* v1.40.0 pipeline (Callahan et al., 2016) conducted further quality control and assignment of taxonomy using the Silva database (version 138.2; Quast et al., 2013). ITS2 data showed that one adult colony was hosting 100% *Durusdinium* spp. symbionts while the remaining 11 colonies were hosting 90–100% *Breviolum* spp., so data from the *Durusdinium*-hosting colony were removed from all downstream analyses, resulting in a final sample size of 11 adult colonies for all metrics.

Raw RNA sequencing reads were processed according to previously established protocols (Lohman et al., 2016; Meyer et al., 2011) with a few modifications using scripts publicly available at https://github.com/z0on/tag-based_RNAseq. Specifically, reads were first quality-trimmed using *Trim Galore!* v0.6.7 (Krueger, 2015), then mapped to relevant reference genomes (Chen et al., 2020; González-Pech et al., 2021; Wong & Putnam, 2022; see supporting information for read mapping strategy) using *bowtie 2* v2.5.1 (Langmead & Salzberg, 2012). Reads with a QMAP ≤10 were removed using *SAMtools* v1.12 (Li et al., 2009), and count matrices were created for each set of mapped files using “featureCounts” from *Subread* v2.0.3 (Liao et al., 2013). Single-nucleotide polymorphisms—identified using *ANGSD* v0.935 (Korneliussen et al., 2014) as previously described (Aichelman et al., 2025)—were used to generate a sample tree, which indicated the absence of clones.

All subsequent data analysis and visualization steps were performed in *RStudio* v2026.09.0+174 running *R* v4.6.1 (R Core Team, 2026). For the temperature, DO, and pH data, values were first visually examined to confirm consistency between tanks of the same treatment, then averaged by treatment for plotting. For physiological metrics, linear mixed-effects models were built relating each metric to the fixed effect of treatment, with tank (and, for the adults, source colony) as a random effect variable. Percent changes in buoyant weight (i.e., calcification) were calculated and used as one response variable. Further, a model was built relating F_v_/F_m_ to the interactive fixed effect of treatment and day, with tank, source colony, and fragment as random effects. For seawater TA data, a model was constructed that related the change in TA to the fixed effect of treatment. All models were confirmed to meet necessary assumptions for parametric statistics (i.e., homogeneity of variance and normality of distribution) by visual inspection of residual plots. The significance levels of model terms were determined using analyses of variance (ANOVA) with type II or III sums of squares, and Tukey’s honest significant difference (HSD) post-hoc tests were used to determine significance levels of pairwise comparisons of estimated marginal means by treatment.

For ITS2 data, the absolute abundances of reads for each sequence were used for principal components analysis (PCA; “prcomp()” function), and differences in communities by treatment were tested using a permutational ANOVA (PERMANOVA; “adonis2()” function) with a Bray-Curtis dissimilarity matrix and 9999 permutations. Next, the relative abundances of reads for each sequence were grouped by strain (e.g., A4a and A4e grouped as A4) for the creation of bar plots. For 16S data, ASVs originating from eukaryotes, chloroplasts, and mitochondria were removed, and then the absolute counts were transformed into relative abundances by sample. The data were filtered to remove ASVs with relative abundances of less than 1% in at least 3 (for the larvae) or 4 (for the adults) samples, followed by principal coordinates analysis (PCoA) with differences in communities by treatment tested using PERMANOVAs. The absolute abundances were used to calculate α-diversity (Shannon index) for each sample, and a linear model/ANOVA/Tukey approach was used to test for differences in this metric by treatment.

Gene expression data were analyzed separately by life stage (larvae and adults) for both coral and symbiont data. First, for the adult coral data, *ComBat-Seq* (Zhang et al., 2020) was used on the raw count data to correct for the effect of genotype. Next, filtering was performed to remove genes expressed with less than 0.5 counts per million in at least 3 (for the larvae) or 4 (for the adults) samples, followed by the application of the *DESeq2* algorithm (Love et al., 2014) modeling the effect of treatment and, for the adult data, controlling for the effect of source colony (design = ∼ source colony + treatment). Resulting normalized counts were used for additional analyses, which included PCAs performed for each dataset using all genes with associated PERMANOVAs testing for the effect of treatment. For the coral data only (due to low read counts for the symbiont data), differentially expressed genes (DEGs) were identified for each treatment contrast, with an adjusted (Benjamini-Hochberg correction) *p*-value cutoff of 0.05 and a log2(fold change) cutoff of 1. Next, a weighted gene correlation network analysis (WGCNA) was performed using all genes following filtering, signed adjacency and topology matrices, a soft-thresholding power of 3, a minimum module size of 30 genes, and a similarity cutoff of 0.7 for module merging. For all WGCNA modules, differences in eigengene expression between treatments were identified using a linear model/ANOVA/Tukey approach.

DEGs and the lists of genes for several WGCNA modules were subjected to gene ontology (GO) enrichment analysis, with all genes retained following filtering in each dataset used as the backgrounds against which to calculate GO term enrichment (over-representation test; Benjamini-Hochberg adjusted *p*-value cutoff = 0.05). GO terms were assigned to genes using the *eggNOG-mapper* v3.0.0-beta6 (Cantalapiedra et al., 2021; Hernández-Plaza et al., 2026) online tool applied to the protein sequences predicted from the *P. astreoides* genome. Additional *R* packages used included *lme4* v2.0.6 (Bates et al., 2015), *emmeans* v2.0.4 (Lenth et al., 2023), *ggplot2* v4.0.3 (Wickham, 2016), *vegan* v2.7.6 (Dixon, 2003), *phyloseq* v1.56.0 (McMurdie & Holmes, 2013), *edgeR* v4.10.5 (Robinson et al., 2010), *clusterProfiler* v4.20.0 (Wu et al., 2021), *WGCNA* v1.74 (Langfelder & Horvath, 2008), and *lubridate* v1.9.5 (Grolemund & Wickham, 2011). Sequencing data were deposited in the National Center for Biotechnology Information’s Short Read Archive under BioProject ID PRJNA1549849, and all other data and code were deposited in a public Dryad repository (Glass & Davies, 2026).

## Results

### Exposure of larvae and adults to the target experimental treatment regimes

For both mesocosm experiments, target treatment conditions were achieved within ∼30–120 min of programmed changes and were stably sustained throughout the experimental periods (Fig. 1). DO levels in the heat, hypoxia, and H+H treatment tanks remained slightly (0.1–0.6 mg L^-1^) lower than those in the ambient tanks throughout the experiments (Fig. 1B,E). However, given that DO levels in all tanks were well above the threshold for normoxia outside of programmed hypoxia exposure periods (Fig. 1B,E), it is unlikely that the small differences in DO levels between treatment groups outside of those periods had any relevant biological effects. Similarly, pH levels were generally highest in the hypoxia and H+H tanks, yet remained between 7.85–8.10 in all treatments throughout the experiments (Fig. S2). Given that the observed ranges in pH levels across all treatments were smaller than those typically experienced by corals in a variety of reef habitats on a daily basis (Brown et al., 2022; Martynek et al., 2026), these differences would also be expected to have minimal physiological effect.

### Heat and hypoxia led to opposite and antagonistic effects on larval settlement

Exposure to heat, hypoxia, and their combination significantly (ANOVA *χ*^2^ = 78.171, *p* < 0.001) influenced larval settlement rates (Fig. 1C). Specifically, heat led to an almost two-fold increase in settlement compared to ambient conditions (means ± SEM of 44 ± 5% vs. 24 ± 2%, respectively; Tukey’s HSD *t* = -4.833, *p* = 0.006), whereas hypoxia led to an approximately three-fold decrease in settlement (7 ± 3%; *t* = 3.995, *p* = 0.017; Fig. 1C). Interestingly, the negative effect of hypoxia on settlement was rescued by the simultaneous exposure to heat (i.e., antagonism), with settlement rates in the H+H group (25 ± 1%) being statistically indistinguishable from those displayed by ambient controls (*t* = -0.240, *p* = 0.995; Fig. 1C).

### Non-ambient treatment exposures led to delayed (i.e., carryover) effects on recruit physiology

Exposure to heat, hypoxia, and their combination had no effect on larval protein content (a proxy for biomass), symbiont density, or symbiont chlorophyll content (ANOVA *p* > 0.05 for all metrics; Table S2; Fig. 2). In contrast, exposure to these treatments as larvae led to significant effects of at least one treatment on all physiological metrics quantified in recruits (*χ*^2^ = 15.518, 22.753, and 19.793, *p* = 0.001, < 0.001, and < 0.001 for protein, symbiont density, and chlorophyll, respectively; Table S2; Fig. 2). For example, recruits previously exposed to hypoxia as larvae had lower protein and higher symbiont chlorophyll content than ambient controls (t = 3.325 and -4.358, *p* = 0.042 and 0.01, respectively; Table S2; Fig. 2A,C). For both of these metrics, recruits exposed to H+H showed a rescue effect, with values that were indistinguishable from ambient controls (*p* > 0.05 for both; Table S2; Fig. 2A,C). By contrast, symbiont densities were lower in recruits previously exposed to heat, hypoxia, and H+H as compared to ambient controls (*t* = 4.301, 3.360, and 3.794, *p* = 0.011, 0.04, and 0.022, respectively), with no differences in this metric between any of the non-ambient treatments (*p* > 0.05 for all; Table S2; Fig. 2B).

**Figure 2.**
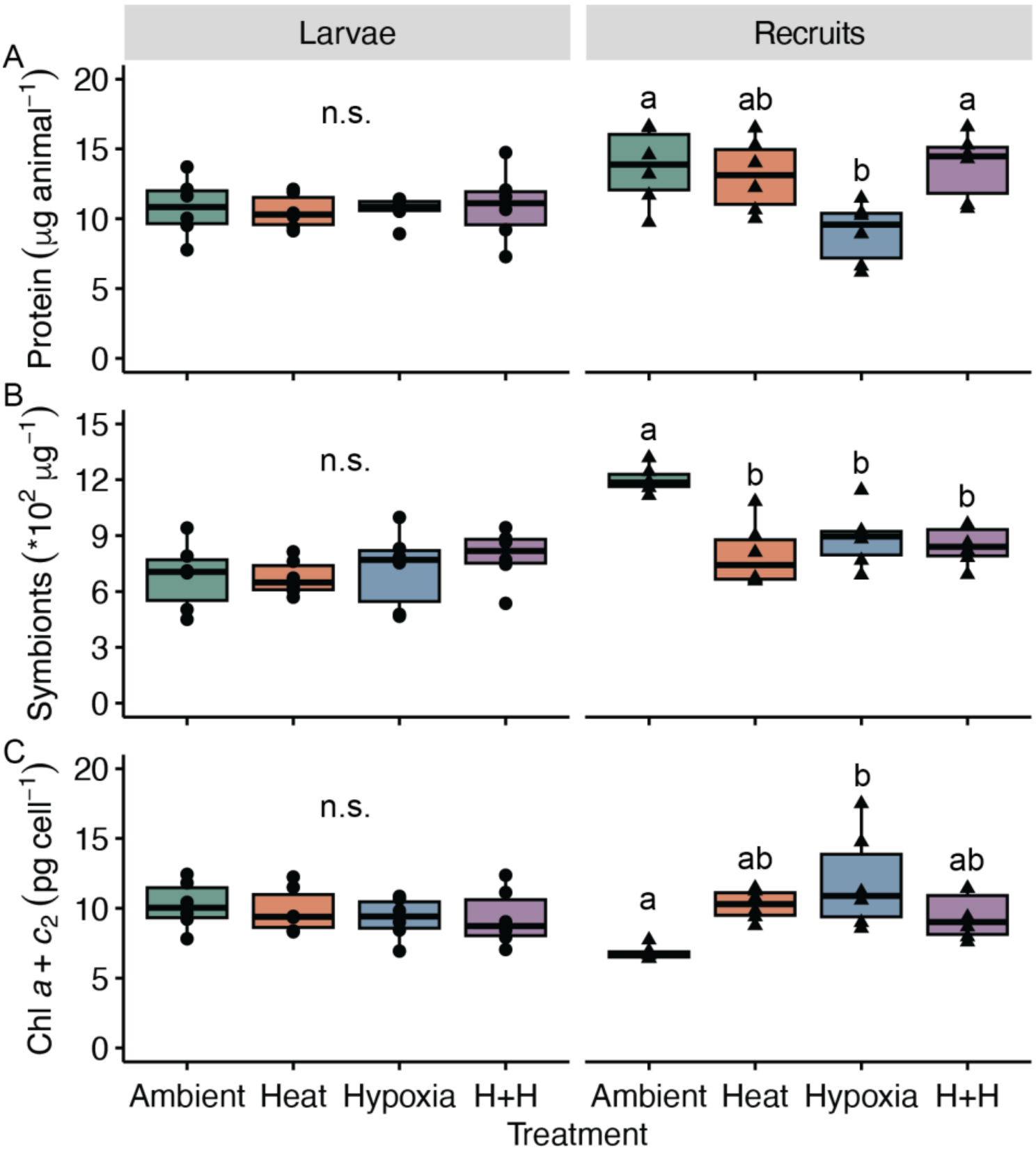
Physiology of larvae and recruits in response to heat and hypoxia treatments. A) Protein content (µg protein per animal), B) symbiont density (10^2^ cells per µg protein), and C) symbiont chlorophyll a + c_2_ content (pg per cell) for larvae (left) and recruits (right) by treatment (N = 6 groups per treatment; H+H = combined heat and hypoxia). Boxplots indicate medians with interquartile ranges and non-outlier minima/maxima. Lowercase letters indicate significance of pairwise comparisons of estimated marginal means between treatments in compact letter display format (n.s. = not significant). The labels below the x-axis in panel C apply to all panels.

### Heat and hypoxia resulted in neutral and antagonistic effects on adult physiology

For the adult colonies, F_v_/F_m_ decreased in heat and H+H treatments over time (*χ*^2^ = 45.112 and 38.435 for day and day*treatment, respectively, *p* < 0.001 for both; Fig. S3A). At the end of the experiment, corals in the ambient and hypoxia treatments exhibited higher F_v_/F_m_ than those in the heat treatment (*t* = 3.296 and -4.061, *p* = 0.025 and 0.006, respectively), whereas corals in the H+H group had no significant difference from those in any other group (*p* > 0.05 for all comparisons; Table S3; Fig. 3A). Treatments also had significant effects on symbiont density (*χ*^2^ = 28.244, *p* < 0.001), with corals in the heat and H+H groups showing lower symbiont densities than those in the ambient and hypoxia groups (*p* < 0.05 for all comparisons; Table S3; Fig. 3B). This loss of symbionts under heat and H+H conditions was correlated with increased normalized red channel intensity (*χ*^2^ = 25.216, *p* < 0.001) for corals in both groups compared to those under ambient conditions (*t* = -3.956 and -5.431, *p* = 0.006 and < 0.001, respectively; Table S3; Fig. 3C). These increases in red intensity were driven by decreases in symbiont density as opposed to symbiont chlorophyll content (*χ*^2^ = 29.385, *p* < 0.001), as evidenced by the significantly higher chlorophyll content per symbiont for corals in the heat and H+H groups as compared to those in both the ambient and hypoxia groups (*p* < 0.05 for all comparisons; Table S3; Fig. 3D).

**Figure 3.**
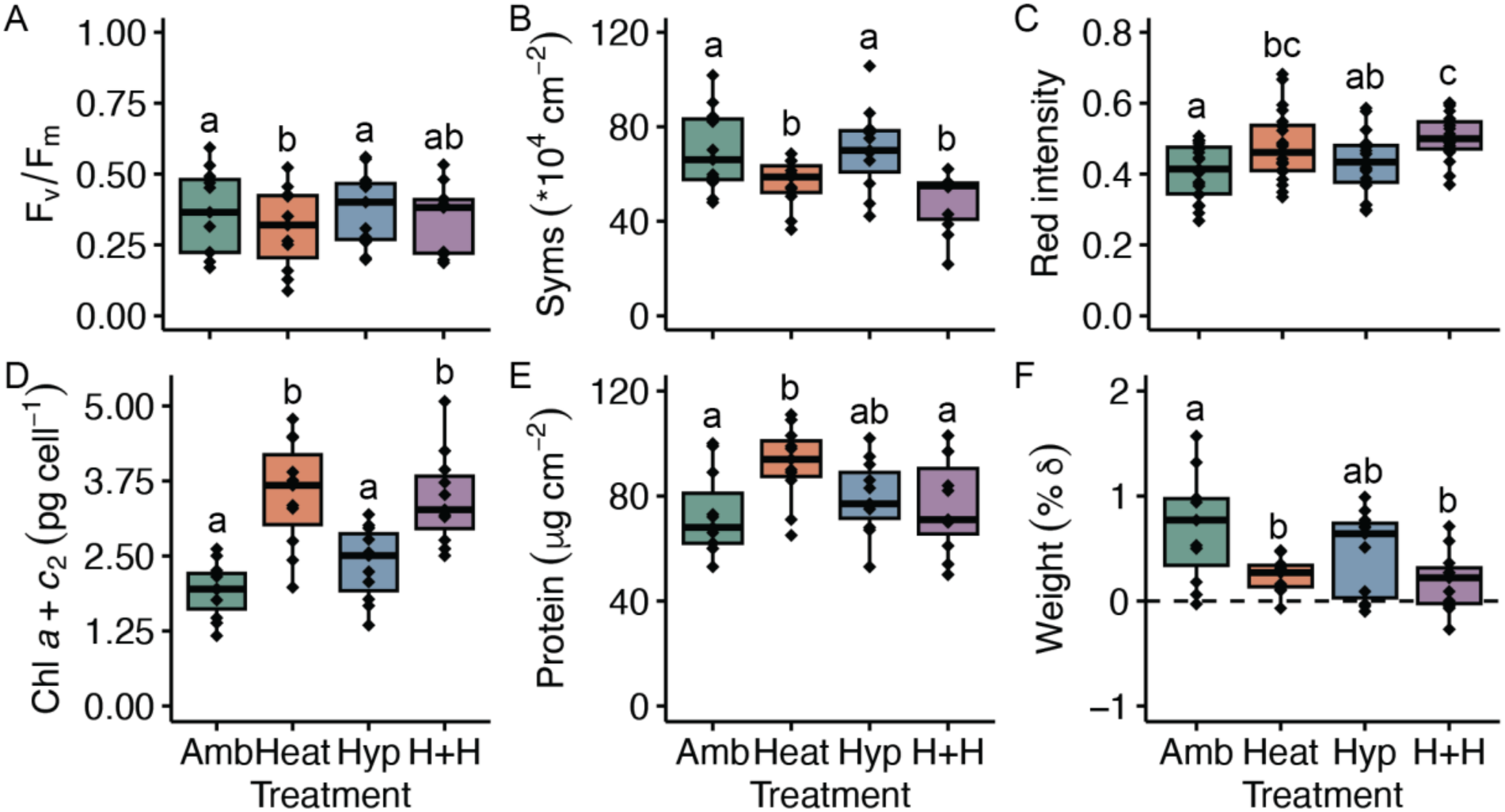
Physiology of adults in response to heat and hypoxia treatments. A) Dark-adapted quantum efficiency of photosystem II (F_v_/F_m_) on experimental day 18, B) symbiont density (10^4^ cells per cm^2^ surface area), C) normalized red channel intensity (arbitrary units; higher = more white/bleached), D) symbiont chlorophyll a + c_2_ content (pg per cell), E) protein content (µg per cm^2^ surface area), and F) change in buoyant weight (%) for adults by treatment (N = 11 [or 22 for red intensity] per treatment; Amb = ambient, Heat = heat, Hyp = hypoxia, H+H = combined heat and hypoxia). Boxplots indicate medians with interquartile ranges and non-outlier minima/maxima. Lowercase letters indicate significance of pairwise comparisons of estimated marginal means between treatments in compact letter display format. The labels under the x-axes in panels D, E, and F apply to the panels in the top row of each column.

For coral protein content (*χ*^2^ = 13.325, *p* = 0.004), heated corals had significantly higher protein content than ambient and H+H corals (*t* = -3.399, *p* = 0.010). There was no difference in protein content between corals in the ambient and H+H groups (*t* = -0.564, *p* = 0.942; Table S3; Fig. 3E). Heat with or without hypoxia was the dominant factor influencing calcification (i.e., change in buoyant weight; *χ*^2^ = 25.322, *p* < 0.001), with significantly lower calcification displayed by corals in the heat and H+H groups compared to those in the ambient group (*t* = 3.978 and 4.518, *p* = 0.036 and 0.022, respectively; Table S3; Fig. 3F). These differences were correlated with a significant effect of treatment on consumed TA (*F* = 0.8735, *p* = 0.0495), with lower TA consumption observed in the heat and H+H tanks compared to the ambient and hypoxia tanks (Fig. S3B), although post-hoc tests failed to identify significant pairwise differences by treatment.

### Algal symbiont communities differed by life stage and were not affected by heat or hypoxia

Mapping and filtering of ITS2 amplicon sequences resulted in a mean ± standard deviation (SD) of 25516 ± 18806 reads per sample (Additional file 1). For both larvae and adults, neither overall community composition (PERMANOVA *F* = 0.784 and 0.186, *p* = 0.611 and 0.996, respectively) nor α-diversity (Shannon index; ANOVA *χ*^2^ = 4.670 and 4.317, *p* = 0.198 and 0.229, respectively; Table S4) was affected by treatment (Fig. S4). Larvae in all treatment groups were dominated (>95% relative abundance for most samples) by strain A4 (*Symbiodinium linucheae*) symbionts (Fig. S5). By contrast, adults displayed dominance (>90% relative abundance for most samples) of strain B5 (*Breviolum* spp.) symbionts, with *Cladocopium* spp. strains present at low (<5%) abundances in many samples for both life stages (Fig. S5).

### Bacterial microbiomes differed by life stage and were impacted by heat and hypoxia in larvae but not adults

Mapping and filtering of 16S amplicon sequences resulted in a mean ± SD of 47607 ± 37587 reads per sample (Additional file 1). For larvae, treatment significantly influenced both community composition (PERMANOVA *F* = 5.088, *p* = 0.001; Fig. 4A) and α-diversity (ANOVA *F* = 3.280, *p* = 0.042; Table S4; Fig. S6A). Heat alone had the strongest influence on the bacterial microbiomes of larvae, as evidenced by the separation between samples from the heat group compared to the other groups in PCoA space (PCo1 = 34% variance, PCo2 = 20% variance; Fig. 4A) and a significant decrease in bacterial α-diversity for larvae exposed to heat compared to those in the ambient control group (*t* = 3.079, *p* = 0.028; Fig. S6A). By contrast, for the adult corals, treatment did not have a significant effect on bacterial microbiome composition (*F* = 1.095, *p* = 0.268; Fig. 4B) or α-diversity (*χ*^2^ = 0.6621, *p* = 0.882; Fig. S6B).

**Figure 4.**
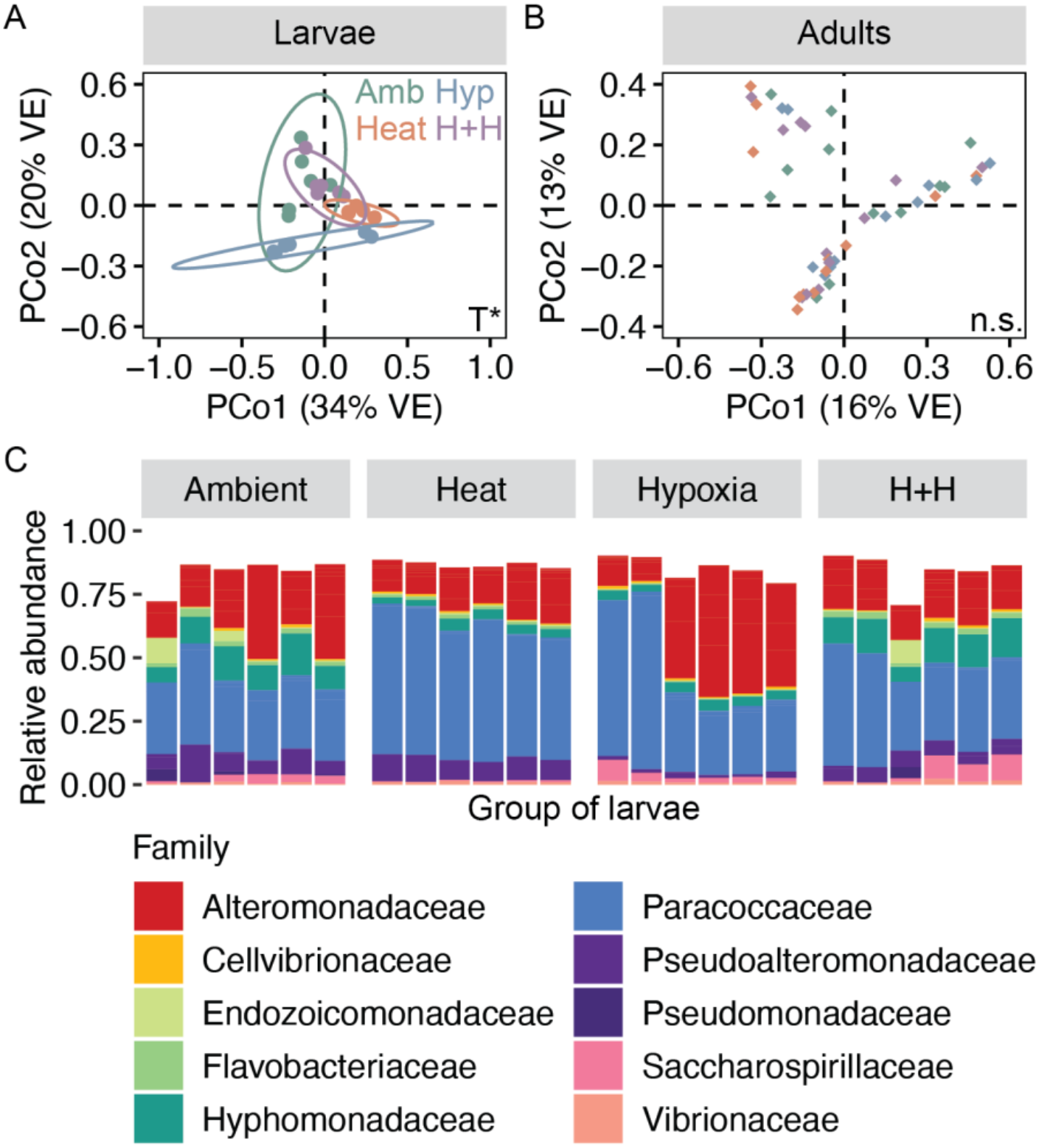
Bacterial microbiome profiles for larvae and adults by heat and hypoxia treatment. A–B) Principal coordinates analyses (PCoAs) of bacterial microbiomes of larvae (N = 6 groups totaling 180 larvae per treatment) and adults (N = 11 per treatment), with points colored by treatment (Amb = ambient, Heat = heat, Hyp = hypoxia, H+H = combined heat and hypoxia). Axes titles display the variance explained (VE) by the first and second principal coordinates. Inset text indicates the significance (*) or lack thereof (n.s.) of treatment (T) in associated permutational analyses of variance. For the larvae, ellipses indicate 95% confidence ranges for the group centroids. The legend in A applies to A and B. C) Relative abundances of bacterial families from 16S amplicon sequencing for groups of larvae (bars) by treatment. Abundances do not total to 1 due to prior filtering of low-abundance families.

At the family level, the bacterial microbiomes of larvae under ambient conditions were dominated (∼20–40% relative abundance) by Alteromonadaceae and Paracoccaceae, with smaller but still detectable relative abundances (∼2–10%) of Hyphomonadaceae and Pseudoalteromonadaceae (Fig. 4C). Relative abundances of Paracoccaceae and Alteromonadaceae increased and decreased, respectively, under heat, but displayed the opposite pattern under hypoxia, and were unchanged in larvae exposed to H+H compared to those under ambient conditions (i.e., antagonism; Fig. 4C). Interestingly, adult microbiomes were more diverse than those of the larvae, and displayed substantially more variation between individuals (Table S4; Fig. S6–7). For example, after filtering out low-abundance taxa, bacteria from ten families made up the microbiomes of larvae, whereas bacteria from 26 families were found in adult microbiomes. Notably, the microbiomes of most adult fragments originating from the same source colonies significantly differed between treatments; however, there were no obvious, consistent treatment effects across all or most of the colonies (Fig. S7).

### Larval gene expression was most strongly impacted by hypoxia alone, whereas adults were most affected by heat regardless of oxygen levels

For larvae, hypoxia had the largest effect on overall gene expression compared to ambient conditions (36071 genes; PC1 = 12% variance, PC2 = 7% variance; Fig. 5A). Similarly, the largest numbers of DEGs were identified between larvae exposed to ambient conditions versus hypoxia (304 genes; Fig. 5C). These DEGs included a *HOX* gene, *KDM6A*, *TADH* (which encodes an open dehydrogenase), and the cilia-related gene *STMND1* (Fig. 5C). Far fewer DEGs were identified when comparing larvae exposed to heat versus H+H or hypoxia versus H+H (8 and 20 genes, respectively; Fig. 5E,G). DEGs between these treatments included ones encoding proteins involved in protein folding and morphogenesis (e.g., *FKBP14*), intracellular (re)cycling of amino acids and other metabolites (e.g., *BHMT* and *PXDN*), and mitochondrial function (e.g., *RPT2*, *CALU*, and *COX7*; Fig. 5G).

**Figure 5.**
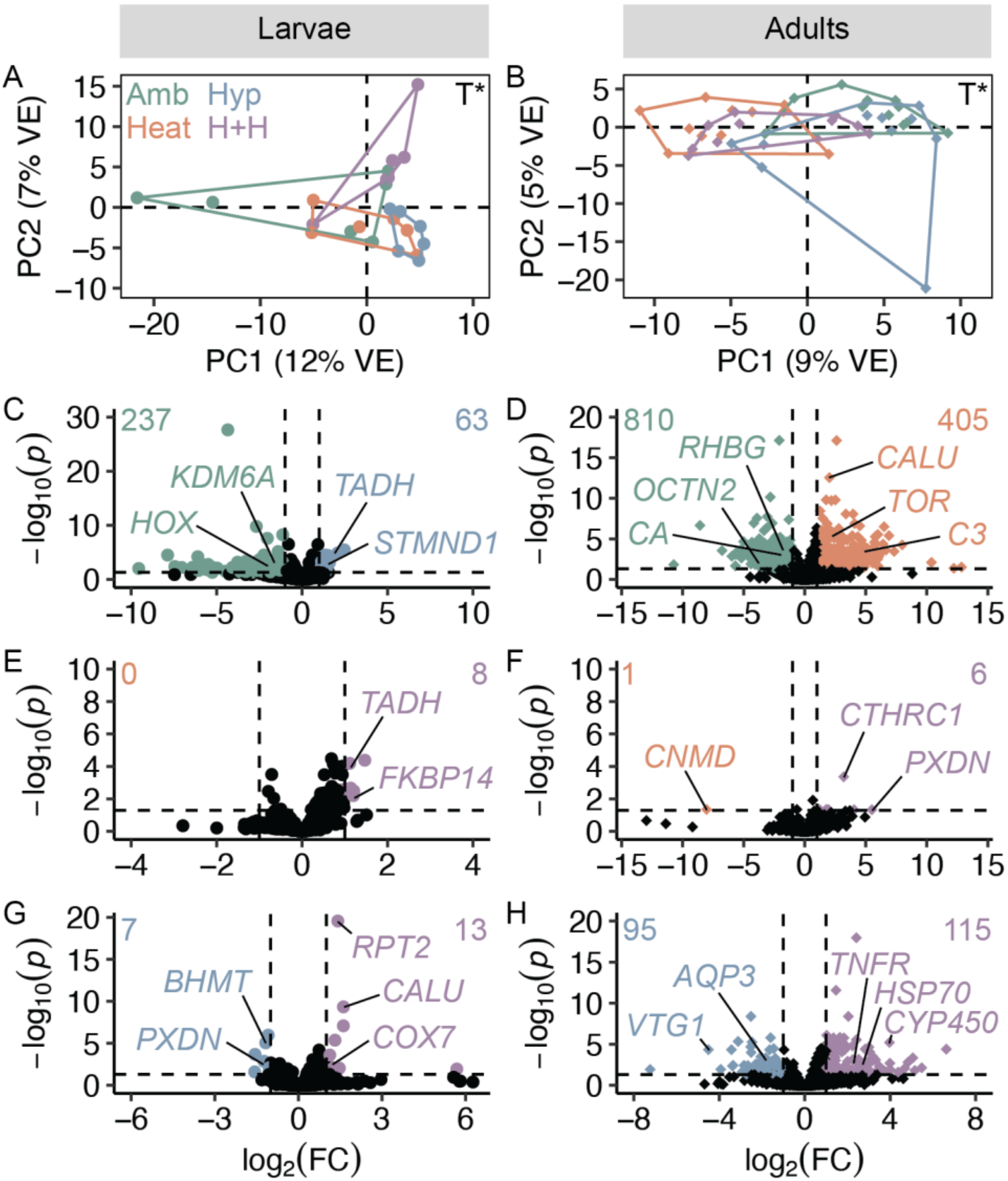
Gene expression profiles and differentially expressed genes for larvae and adults in response to different heat and hypoxia treatments. A–B) Principal components analyses (PCAs) of transcriptomes of larvae (N = 6 groups of larvae totaling 180 larvae per treatment) and adults (N = 11 per treatment), with points colored by treatment as indicated by the legend in panel A (Amb = ambient, Heat = heat, Hyp = hypoxia, H+H = combined heat and hypoxia). Points representing samples from the same treatment are connected by convex hulls, and inset text indicates the statistical significance (*) of treatment (T) in associated permutational analyses of variance. C–H) Log_2_(fold change [FC]) and -log_10_(adjusted p-value) for all genes (points) in larvae (panels C, E, and G) and adults (panels D, F, and H), with statistically significant DEGs colored by the treatment group of animals in which the genes had significantly higher expression. Inset numbers indicate the number of DEGs by treatment, and text insets with pointers indicate various genes of interest. The labels on the x-axes in panels G and H apply to the two rows of panels above. The legend in panel A applies to all panels.

Adult transcriptomes were most strongly influenced by heat with or without the addition of hypoxia (34319 genes; PC1 = 9% variance, PC2 = 5% variance; Fig. 5B). The largest number of DEGs was identified when comparing adults exposed to ambient conditions versus heat alone (1215 genes; Fig. 5D). These DEGs included ones with functions in mitochondrial metabolism (e.g., *OCTN2*), calcification (e.g., a carbonic anhydrase), symbiotic nutrient exchange (e.g., *RHBG*), metabolic regulation of cell growth (e.g., *TOR*), protein folding (e.g., *CALU*), and innate immunity (e.g., *C3*; Fig. 5D). Fewer genes were identified that showed differential expression between adults exposed to heat or hypoxia alone versus H+H (7 and 95 genes, respectively; Fig. 5F,H), with this group of genes including ones involved in cellular responses to hypoxia and oxidative stress (e.g., *CTHRC1* and *PXDN*), water transport (e.g., *AQP3*), calcification (e.g., *VTG1*), the cellular heat stress response (e.g., *HSP70*), detoxification (e.g., *CYP450*), and innate immunity (e.g., *TNFR*; Fig. 5F,H).

### Network analyses contextualized physiological outcomes and implicated cilia in the response to combined heat and hypoxia for both larvae and adults

For both larvae and adults, WGCNAs identified 30 modules of coexpressed genes in each dataset ranging in size from 104–13278 genes, with several of these modules displaying statistically significant differences in mean eigengene expression by treatment (Fig. 6). Mirroring the rescue effect of H+H on several physiological metrics, the larvae dark turquoise module (621 genes) showed significantly higher eigengene expression in larvae exposed to ambient conditions versus heat (*t* = 3.299, *p* = 0.017), but no difference between ambient and H+H (*t* = - 0.053, *p* = 1; Fig. 6A). Significant GO terms for the dark turquoise module (49 terms) were related to translation and immunity (Fig. 6A). Reflecting the dominant effect of heat on adult physiology, the adult blue and turquoise modules (4203 and 13278 genes, respectively) showed significant differences in expression between heated and non-heated treatments (*p* < 0.05 for all comparisons; Fig. 6C,E). Significant GO terms for the blue module (243 terms) were related to immunity, the unfolded protein response, and processes regulating cell numbers and metabolism (e.g., mitosis and autophagy; Fig. 6C). For the turquoise module (61 terms), significant GO terms were related to cellular metabolism and different processes regulating cell numbers as compared to those associated with the blue module (e.g., DNA replication and mitosis; Fig. 6E). The pale turquoise module (1406 genes) in the larvae dataset was similar to the dark magenta module (124 genes) for the adults, with genes in both modules contributing to the enrichment of cilia-related terms such as “cilium movement” (40 and 23 genes, *z* = 8.916 and -19.505, and *p* < 0.001 for larvae and adults, respectively) and “cilium-dependent cell motility” (16 and 6 genes, *z* = 6.190 and 8.241, and *p* < 0.001; Fig. 6D). Full details regarding results from transcriptomic analyses are present in the supplementary results.

**Figure 6.**
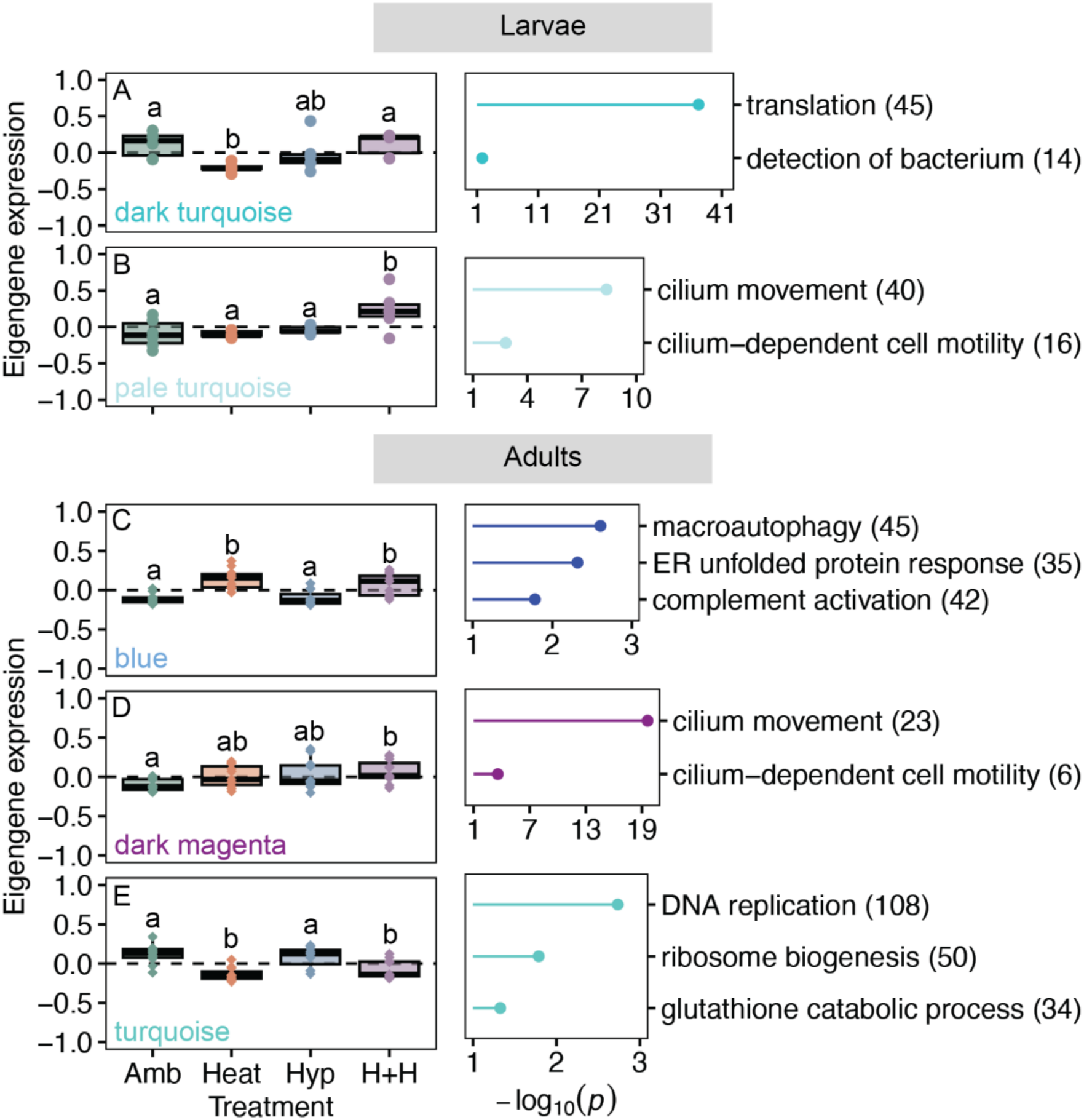
Eigengene expression by heat and hypoxia treatment and gene ontology terms for weighted gene correlation network analysis modules for larvae and adults. A–E) On the left of each panel, eigengene expression for each sample (points) for larvae (top; N = 6 groups totaling 180 larvae per treatment) and adults (bottom; N = 11 per treatment) by treatment (Amb = ambient, Heat = heat, Hyp = hypoxia, H+H = combined heat and hypoxia). Inset text denotes the module, and boxplots indicate medians with interquartile ranges and non-outlier minima/maxima. Lowercase letters indicate significance of pairwise comparisons of estimated marginal means between treatments in compact letter display format. On the right of each panel, dot plots for gene ontology terms significantly enriched for each module. Terms are organized by -log_10_(adjusted p-value) in descending order, and parentheses at the end of each term indicate the number of genes contributing to the significant enrichment of the term. Dots and lines are colored by the module as indicated by the inset text in the corresponding boxplots. The titles for the x-axis in panel E apply to all panels above.

## Discussion

Here, we investigated how heat and hypoxia interact to influence holobiont structure and function across life stages in the reef-building coral *P. astreoides*. Exposure to hypoxia alone had the most severe impact on larvae and recruits, whereas adults were most negatively affected by exposure to heat regardless of oxygen levels. These different sensitivities reflected life stage-specific biology: hypoxia disrupted aerobic respiration—a critical cellular process used by larvae to meet the high energetic demands of substrate probing, settlement, and metamorphosis—whereas heat disturbed the symbiotic nutrient exchange necessary to support adult performance. Surprisingly, combined heat and hypoxia mostly led to neutral or antagonistic effects that sometimes improved outcomes compared to either stressor alone. This finding contrasted expectations based on physiological theory and results from other marine invertebrate species. Together, these findings demonstrate that effects of exposure to multiple stressors can be difficult to predict and variable within and between life stages, thus emphasizing the importance of experimentally validating organismal performance under multistressor scenarios.

### Larvae exposed to hypoxia alone incurred a metabolic cost that led to negative carryover effects on recruit performance

Larvae exposed to heat, hypoxia, and the combination of these stressors did not display overt physiological declines or changes in symbiont community composition; however, gene expression patterns and microbiome profiles revealed effects of stress exposure that profoundly influenced downstream developmental outcomes. For example, despite the short duration of the exposure period and subsequent days of recovery under ambient conditions, animals previously exposed to hypoxia displayed poor settlement rates (∼7%) and no post-settlement increase in protein content (a proxy for biomass). Transcriptomic evidence suggested that these outcomes reflected delayed (i.e., carryover) effects of disrupted aerobic metabolism during hypoxia exposure, which would be predicted to result in an energetic deficit. For example, larvae exposed to hypoxia displayed upregulation of genes involved in anaerobic energy production, including one gene predicted to encode an opine dehydrogenase. These enzymes support anaerobic metabolic pathways (e.g., glycolysis) that can permit ATP production in corals under hypoxic conditions (Linsmayer et al., 2020, 2024; Murphy & Richmond, 2016). However, these anaerobic pathways produce far less ATP than aerobic cellular respiration, so relying on anaerobic ATP production (even for short periods) likely would have left larvae in an energetically depleted state (Livingstone, 1991). Furthermore, the metabolic effects of exposure to hypoxia may have been compounded by changes in holobiont nutrient cycling resulting from hypoxia-induced shifts in microbiome community composition. For example, hypoxia led to decreased abundance within larval microbiomes of bacteria in the family Hyphomonadaceae, which can play an important role in nitrate cycling within marine invertebrate holobionts (Abraham & Rohde, 2014). These results emphasize that daytime O_2_ production by symbionts is insufficient to protect *P. astreoides* larvae from nighttime hypoxia—a finding consistent with previous results from this and other coral species demonstrating that DO is a central factor influencing the performance of larvae and recruits (Alderdice, Pernice, et al., 2022; Brown et al., 2026; Glass & Barott, 2025a, 2025b; Jorissen & Nugues, 2021; Mallon et al., 2023).

In contrast to hypoxia, exposure to heat alone had minimal impacts on the physiology of larvae and recruits, and even improved settlement rates compared to animals exposed to ambient conditions. These results were not entirely surprising given that larvae of vertically transmitting coral species typically display lower reliance on their symbionts compared to adult corals due to having access to egg-derived lipid stores (Huffmyer et al., 2025; Kopp et al., 2016) and the ability to employ protective mechanisms (e.g., increased nitrogen assimilation; Huffmyer et al., 2024) to mitigate the negative effects of heat stress often observed in adults (Kitchen et al., 2022; Sun et al., 2024). However, larvae exposed to heat still showed transcriptomic signs of stress (e.g., decreased expression of genes and gene networks involved in transcription) and decreased bacterial microbiome diversity, while recruits previously exposed to heat as larvae displayed lower symbiont densities than controls. These observations indicate that heat had lasting effects on holobiont composition and function in larvae and recruits, as has also been observed in early life stages of a diversity of other coral species (Loures et al., 2025; Walker et al., 2024). Together, these findings highlight that the effects of abiotic stressors on coral larvae and recruits can persist across life stages and depend on the exposure type and duration.

### Heat-induced dysbiosis was the dominant driver of physiological declines in adults

In contrast to larvae, which were sensitive to hypoxia but relatively resilient to heat, adults were strongly impacted by exposure to heat regardless of oxygen levels. Physiological and transcriptomic phenotypes indicated dysbiosis as the primary driver of heat-induced declines. Evidence for dysbiosis at the physiological level included decreases in F_v_/F_m_ and symbiont density accompanied by increases in red channel intensity (a proxy for bleaching) and symbiont chlorophyll content. Transcriptomic profiles corroborated dysbiosis, with many genes involved in symbiotic nutrient exchange (e.g., *RHBG*; Maruyama et al., 2026) displaying decreased expression in adults exposed to heat compared to those under ambient conditions. The loss of symbionts (and, by extension, the photosynthetically derived nutrients they provide) resulted in an energetic imbalance for the coral hosts, as evidenced by declines in calcification to near-zero levels along with the downregulation of genes involved in calcification (e.g., *VTG1* and a carbonic anhydrase), the upregulation of genes and gene networks involved in autophagy, and the downregulation of genes and gene networks involved in cell division and associated processes. Heat also imposed proteostatic and endoplasmic reticulum (ER) stress, and led to activation of innate immunity pathways—all responses commonly observed under heat stress in corals (Dixon et al., 2020; Glass, Abraham, et al., 2026; Molinari et al., 2025).

Notably, these molecular and physiological outcomes were not accompanied by changes in the symbiont communities associated with adult colonies, indicating high stability of these relationships under stress. Furthermore, there was no consistent effect of heat on host-associated bacterial communities, which was surprising given that effects of heat on microbiome composition were observed here in larvae and are common in adult corals under heat and other stressors (van Oppen & Blackall, 2019; Voolstra et al., 2024). This result may reflect the so-called “Anna Karenina principle,” which posits that organisms experiencing stress-induced dysbiosis display increased between-individual variability in microbiome community composition (Zaneveld et al., 2017). This hypothesis is supported by the observation that fragments derived from the same source colony (i.e., genotype) displayed substantial variability in microbiome community composition across treatments. These findings together highlight that heat is a dominant abiotic driver of physiological status in adult *P. astreoides*, with underlying effects of this stressor on holobiont dynamics being genotype-specific.

In contrast to adults exposed to heat, those exposed to hypoxia alone showed minimal physiological disruption, although a few subtle effects indicated that prolonged exposure may have proven harmful. For example, red channel intensity, protein content, and net calcification displayed by adults exposed to hypoxia were not statistically different from those displayed by controls, but were also not different from those displayed by animals exposed to heat alone. These patterns indicate that adults exposed to hypoxia were experiencing a low amount of physiological stress that likely would have worsened with extended exposure. These findings demonstrate that nighttime hypoxia is sufficient to induce physiological stress even with daytime normoxia, thus extending previous observations that exposure to constant hypoxia for days to weeks can harm adult corals including *P. astreoides* (Johnson et al., 2026; Johnson et al., 2021; Mallon et al., 2025; Swaminathan et al., 2024).

### Cilia likely contributed to complex effects of combined heat and hypoxia across life stages

The observation of several neutral and antagonistic effects of combined heat and hypoxia across life stages was surprising, and gene expression profiles pointed to important roles for a few key cellular and metabolic processes in producing these effects. For example, multiple genes with higher expression in larvae exposed to combined heat and hypoxia versus hypoxia alone were involved in mitochondrial oxidative phosphorylation (e.g., *COX7*), suggesting that larvae exposed to combined heat and hypoxia were better able to sustain ATP production through aerobic cellular respiration compared to those exposed to hypoxia alone. Additionally, larvae exposed to combined heat and hypoxia versus hypoxia alone showed upregulation of several genes involved in proteasomal activity, indicating increased protein turnover that should have been beneficial for performance given that both heat and hypoxia can induce protein misfolding in cnidarians (Alderdice, Perna, et al., 2022; Alderdice, Pernice, et al., 2022; Glass et al., 2025; Kvitt et al., 2022). These findings contrasted those from adults, with most DEGs between adults exposed to heat and hypoxia versus either stressor alone having functions in tissue growth and remodeling (e.g., *CNMD*, *CTHRC1*, etc.). These results suggest that larvae and adults used broadly divergent mechanisms to respond to combined heat and hypoxia.

One notable exception to the pattern of divergent responses to combined heat and hypoxia between larvae and adults was the importance for both life stages of genes involved in cilia biogenesis and function, which likely helped offset the metabolic burden of combined stress exposure. Across both life stages, WGCNA identified networks of cilia-related genes that were uniquely upregulated in animals exposed to combined heat and hypoxia but not either stressor alone. Increased investment in cilia biogenesis and/or function under combined heat and hypoxia would be predicted to support performance by promoting augmented diffusion of gasses (e.g., O_2_ and CO_2_ consumed and produced, respectively, via cellular respiration) and metabolic wastes (e.g., nitrogenous compounds produced during protein turnover) across the tissue concentration boundary layer. These observations are concordant with a growing understanding that ciliary activity can be a central factor determining the fate of corals exposed to heat stress (Dhillon et al., 2026; Pacherres et al., 2020, 2026). For example, increased ciliary beating under elevated temperatures can offset tissue-level O_2_ limitation precipitated by the combination of heat-associated seawater deoxygenation, symbiont loss, and increased aerobic metabolism (Pacherres et al., 2026). These findings suggest that the heat exposure regime used in the current study was sufficient to promote ciliary function without leading to the collapse of ciliary beating observed in corals under extreme acute heat stress (Pacherres et al., 2026).

These observations further indicate that differences in the intrinsic properties of cilia between coral species may contribute to interspecific variation in sensitivity to combined heat and hypoxia. For example, in agreement with our observations here from *P. astreoides*, other *Porites* species display neutral or antagonistic effects of combined heat and hypoxia on physiology (Jain et al., 2023; Johnson et al., 2026), while species in other genera (e.g., *Acropora*, *Montipora*, and *Siderastrea*) display synergistic negative effects of combined exposure (Alderdice et al., 2021; Jain et al., 2023; Johnson et al., 2026). Such interspecific variation has previously been attributed to differences in baseline expression and copy numbers of hypoxia-response genes (Alderdice et al., 2021; Alderdice, Hume, et al., 2022), as well as colony growth form (e.g., massive vs. branching; Alderdice et al., 2021; Jain et al., 2023; Johnson et al., 2026). Our observations here support the hypothesis that these factors interact with species-specific cilia biology to determine responses to combined heat and hypoxia. These species-specific molecular and morphological traits likely also interact with ecosystem-scale processes such as community metabolism and flow regimes (Diaz et al., 2026; Fifer et al., 2021) during marine heatwaves and hypoxic events to ultimately determine coral outcomes. Overall, these observations provide a rich set of hypotheses for further investigation related to possible roles of cilia in coral stress tolerance.

## Conclusions

As marine heatwaves and hypoxic events continue to decimate coral reef ecosystems across the globe (Altieri et al., 2017; Reimer et al., 2024), understanding and predicting effects of multiple stressors on corals is an increasingly critical challenge. Our experiments highlight that expectations for organismal outcomes under combined stressors that are based on physiological theory are not always accurate, thus underscoring the need for empirical foundations to inform predictive models and conservation efforts. More broadly, this work also demonstrates the value of integrating data across biological scales and life stages for understanding the complex effects of combined stressors on corals.

## Acknowledgements

Larvae were collected and transferred to Boston University under permit FKNMS-2023-178 (to V.J.P.) and authorization FKNMS-2026-167 (to B.H.G.). The authors thank Joe Kuehl, Erich Bartels, and Harrison Albert for assistance with obtaining adult colonies, and the staff of the Smithsonian Marine Station for experimental support. Sequencing services were performed by the Genomics Core Facility at Tufts University and the Genomic Sequencing and Analysis Facility at UT Austin (RRID#: SCR_021713). Some analyses were conducted on the BU Shared Computing Cluster. This work was supported by National Science Foundation Ocean Sciences Postdoctoral Research Fellowship award 2506815 and a Smithsonian Marine Station Short-Term Fellowship (to B.H.G.). This is contribution #XXX from the Smithsonian Marine Station.

## Data availability statement

All original data and code supporting the conclusions of this study are publicly available through the National Center for Biotechnology Information Sequence Read Archive under PRJNA1549849 and in a Dryad repository (Glass & Davies, 2026).

## Author contributions

B.H.G — conceptualization, methodology, software, validation, formal analysis, resources, data curation, writing - original draft, writing - review & editing, visualization, supervision, project administration, funding acquisition

C.L.D. — methodology, validation, investigation, writing - review & editing

L.J.H. — investigation, writing - review & editing

R.M.W. — investigation, writing - review & editing

J.S. — investigation, writing - review & editing

T.P. — investigation, writing - review & editing

T.C. — investigation, resources, writing - review & editing, supervision

T.D.G. — resources, writing - review & editing, supervision

V.J.P. — methodology, validation, investigation, resources, writing - review & editing, supervision, project administration

S.W.D. — methodology, validation, resources, writing - review & editing, supervision, project administration

## Conflicts of interest

The authors declare that they have no conflicts of interest.

## Notes

https://doi.org/10.5061/dryad.k0p2ngfqt

### Competing Interest Statement

The authors have declared no competing interest.

