## supporting information for "Complex interactive effects of heat and hypoxia across life stages in a reef-building coral"

*Correspondence to:
Benjamin H. Glass (bglass1@bu.edu)
Sarah W. Davies (daviessw@bu.edu)


**Supplementary Materials and Methods**

**Supplementary Results**

**4 Supplementary Tables and 8 Figures**

**Supplementary References**

### Supplementary materials and methods

#### *Collection of larvae*

Larvae of *P. astreoides* were collected upon natural release by adult colonies (Fig. S1A). First, adult colonies (N = 15; surface area = ~120–300 $cm^2$) were collected on SCUBA using hammers and chisels at depths between ~3–5 m at Big Pine Ledges Reef, FL, USA (24.553450, -81.378850) on 1 May 2026. Following collection, colonies were transported to Reef Renewal’s Big Pine Nursery (an in-water nursery), where they were maintained for 12 days under conditions (i.e., temperature, DO, light, etc.) similar to those at the source reef, which were not profiled. On 13 May 2026, the colonies were transported to Mote Marine Laboratory (Summerland Key, FL, USA), where they were placed in an outdoor holding tank that was held at ~27.5–28°C, well-mixed and normoxic, and under ambient lighting.

Just before sunset on each of 13 and 14 May 2026 (i.e., 3 and 2 nights before the new moon, respectively), adult colonies were set up for overnight collection of larvae according to established methods (Fig. S1B; Goodbody-Gringley et al., 2018; Kuffner et al., 2006). First, each colony was placed in a kitchen mixing bowl with a tube providing gently flowing seawater to each bowl, and the curved handles of the bowls were placed in modified tri-pour containers with mesh bottoms (pore size = 180 µm; Fig. S1B). The seawater level in the holding tank was lowered to a point just below the tops of the mixing bowls, ensuring that larvae released overnight were carried by the seawater into the containers (Fig. S1B). Following the first night, larvae released by all of the colonies were combined into a single pool and transferred to a bucket with a mesh bottom, which was placed in the same holding tank with the colonies. Following the second night, larvae released by all colonies over both nights were combined into multiple pools, then distributed across 500-mL bottles. Larvae were then transported in these bottles inside a cooler to the Smithsonian Marine Station (SMS; Fort Pierce, FL, USA) for use in experiments. Adult colonies from which larvae were collected were later returned to the source reef, where they were cemented to the reef substrate using marine epoxy.

*Collection of adult colonies and preparation of fragments*

Permit limitations precluded performing experiments using the same adults from which larvae were collected; therefore, a separate set of adult colonies (N = 12; surface area = ~160–400 $cm^2$) were sourced from the Florida Keys National Marine Sanctuary for use in experiments. These colonies were originally collected at Spanish Harbor Bridge, Big Pine Key, FL, USA (24.649000, -81.320167) in June 2025. Following collection, colonies were maintained in an in-water nursery at the Nancy Foster Florida Keys Environmental Complex in Key West, FL, USA. On 14 May 2026, these additional colonies were transferred from the nursery to Mote Marine Laboratory, where they were maintained in an outdoor holding tank with the colonies from which larvae were collected (see above). The additional colonies were also set up for overnight collection of larvae as described above; however, none of the colonies released larvae. On 15 May 2026, the additional adult colonies were transported to SMS, where they were maintained in an indoor holding tank that was held at ~27.5–28°C, normoxic, and illuminated on a 12-h:12-h day:night cycle (maximum daytime photosynthetically active radiation [PAR] = ~200 µmol photons $m^{-2}$ $sec^{-1}$). On 19 May 2026, a diamond band saw (Gryphon) was used to cut each colony into 8 similarly sized fragments (surface area = ~20–55 $cm^2$; Fig. S1C), which were glued to labeled ceramic disks and returned to the holding tank. Fragments were given 8 days of recovery prior to use in experiments.

*Setup and monitoring of aquarium mesocosm system*

The aquarium system used for mesocosm experiments was set up at SMS as previously described (Johnson et al., 2021; Mallon et al., 2023, 2025; Swaminathan et al., 2024), with a few modifications. Briefly, the system consisted of 12 independent tanks (capacity = 40 L), of which 3 tanks were assigned to each of the 4 treatment groups: ambient, heat, hypoxia, and combined heat and hypoxia (H+H) (Fig. S1D). Each tank was outfitted with the following equipment: an aquarium pump (30 W), by which filtered (0.5 µm followed by 0.2 µm) seawater was constantly recirculated (flow rate = ~650 L $h^{-1}$) via plastic tubing (diameter = 3 cm) through a combined heater-chiller (Aqua Logic); temperature (Neptune Systems), DO (OxyGuard), and pH (Neptune Systems) probes connected through a series of controller modules to an A3 Apex Pro Controller (Neptune Systems); air stone disks (diameter = ~3.81 cm) connected via plastic tubing (diameter = 1 cm) through electronic solenoid valves (powered by Apex Energy Bars; Neptune Systems) to cylinders containing gasses ($N_2$ and $CO_2$; for hypoxic treatments) or a pressurized air source (for normoxic treatments); and an LED light (AquaIllumination) providing 7-color illumination (PAR = ~200 µmol photons $m^{-2}$ $sec^{-1}$; Fig. S1E). After the tanks were filled with seawater, a handheld probe (MQ-510; Apogee Instruments) measured PAR levels at the bottom of each tank, and light settings were adjusted to limit differences in readings to a maximum of 20 µmol photons $m^{-2}$ $sec^{-1}$ within and between tanks. Lights were set to a 12-h:12-h day:night cycle with the illuminated period lasting from 9am–9pm. The seawater used to fill the tanks was sourced from the St. Lucie Nuclear Power Plant’s intake reservoir, and was originally collected ~15 km offshore. Following collection from the reservoir, the seawater was transported to SMS, filtered to 0.2 µm, and stored in a polyethylene tank until use.

Experiments involving larvae/recruits and adults were performed over the course of a combined 23 days, and there was a 7-day break period between the two experiments, so the mesocosm system was operated for a total of 30 days. Over this period, a handheld multiparameter probe (YSI ProQuatro; calibrated every 2–3 days according to the manufacturer’s instructions) was used every 2–3 days to verify tank probe readings and monitor drift to determine when calibrations were needed. Tank temperature probes were calibrated according to the manufacturer’s instructions at the start of each experiment, and showed high agreement (±0.1°C) with the handheld probe throughout the experiments. The tank DO probes were calibrated and the internal electrolyte solution and membranes were replaced according to the manufacturer’s instructions at the start of each experiment. These probes also showed high agreement (±0.2 mg DO $L^{-1}$) with the handheld probe after applying a salinity correction (correction factors determined using the United States Geological Survey DOTABLES tool available online at https://water.usgs.gov/water-resources/software/DOTABLES/). Tank pH probes were calibrated according to the manufacturer’s instructions using calibration solutions (total scale pH [$pH_T$] = 7 and 10; fresh solutions used for each calibration) every 3–4 days, and similarly showed high agreement (±0.02 units) with the handheld probe. The high concordance between the tank and handheld probes was in part the result of several weeks of rigorous testing of equipment prior to the experiments. During this testing, any tank probe or controller module producing readings with deviations from the handheld probe larger than those listed above (after multiple attempts at calibration) was replaced.

Tanks were topped off with fresh water purified via reverse osmosis (RO) every 3–4 days to maintain salinity between ~34.5–36.5 ppm as measured by the same handheld probe. In the break period between the two experiments, the tanks were emptied of seawater, all of the equipment was cleaned, and the probes were re-calibrated before new filtered seawater was added to the tanks. Cylinders containing gasses ($N_2$ and $CO_2$) were replaced every 2–3 days to maintain adequate gas pressure. During the larval experiment, the Apex data logging interval was set to 1 min, whereas the interval was 15 min for the adult experiment due to a difference in the total duration between the two experiments.

##### *Larval treatment exposures and sampling*

Prior to the start of the larval experiment, all mesocosm tanks were given several days to cycle and achieve ambient conditions, which were 27.5°C and normoxic (>6 mg DO $L^{-1}$) due to equilibration of DO with the air. Upon arrival at SMS, larvae were transferred from the 500-mL transport bottles back into modified buckets with mesh bottoms, which were then placed in a holding tank at 27.5°C. Next, groups of 120–200 larvae were transferred to each of 48 plastic chambers with mesh ends (pore size = 180 µm; Fig. S1F). To ensure that only healthy larvae were used in experiments, larvae that displayed abnormal morphologies, coloration, and/or swimming patterns (as determined by eye; Fig. S1A) were not transferred to the chambers. Next, chambers containing larvae were placed in the tanks ($N = 4$ chambers per tank with a total of ~1680 larvae per treatment), with random assignment of the chambers to the different tanks. Chambers containing larvae were placed in the tanks by 7pm, and this was considered the start of the experimental period on day 1 (Fig. 1A–B).

On the same day at 11pm (i.e., after larvae had been present in the tanks for 2 h in the light and 2 h in the dark under ambient conditions; Fig. 1A–B), the temperature in the heat and H+H treatment tanks was raised to 30.5°C (i.e., ambient +3°C). After an additional 1 h (i.e., day 2 at 12am), an Apex program was activated to deoxygenate the hypoxia and H+H treatment tanks to a target DO level of 2 mg $L^{-1}$. Deoxygenation was achieved by bubbling $N_2$ into tanks through the electronic solenoid valves, which were programmed to close (thereby preventing further deoxygenation) when the target DO level was reached, and to open again if the DO level rose above the target. Bubbling of $N_2$ excludes both $O_2$ and $CO_2$ from seawater; therefore, to avoid changes in pH caused by $CO_2$ loss, electronic solenoid valves on the $CO_2$ lines and under control of the pH probes in the hypoxia and H+H tanks were programmed to open and close as needed to maintain the pH within a target range of 7.95–8.15 (Fig. S2A). Air was bubbled into the tanks for the ambient and heat treatments as a methodological control.

On day 2 starting at 6am (i.e., 6 h after the start of the deoxygenation period; Fig. 1A–B), larvae were sampled from each of two chambers per tank, which were randomly selected across all of the tanks. For later molecular analyses (see below), one group of 30 larvae per chamber was preserved in 100% ethanol (with minimal seawater), and an additional group of 30 larvae per chamber in 500 µL of seawater was frozen for later physiological analyses. Sampling resulted in a total 12 groups of 30 larvae per treatment ($N = 360$ larvae per treatment) preserved for each type of analysis, and all samples were stored at -80°C.

Due to the unavoidable time requirement of collecting and preserving samples, sampling was not complete until ~7:30am, meaning that larvae in the last groups to be sampled would have been exposed to the treatment conditions for up to 90 min longer than larvae in the first groups to be sampled. We recognize this as an inherent limitation to the study and encourage consideration of this aspect of the study design in interpretation of the results. However, we also note that randomly selecting chambers for sampling should have prevented a systemic confounding effect of sampling order, leading us to believe that subsequent comparisons of outcomes between treatments were robust despite this limitation. Relatedly, we note that the remaining chambers in the tanks (two chambers per tank) after sampling were present in the tanks throughout the treatment and sampling periods, meaning that all larvae in those chambers were exposed to the treatment conditions for equal amounts of time. These larvae were used for settlement trials and subsequent sampling as described below, while any larvae remaining in the chambers used for sampling were discarded to avoid potential confounding effects of the sampling procedure on subsequent outcomes.

##### *Quantification of settlement and sampling of recruits*

On day 2 at 9am (i.e., 9 h after the start of the deoxygenation period and 1.5 h after sampling of larvae was completed; Fig. 1A–B), all tanks were returned to ambient conditions. On the same day at 3pm (Fig. 1A–B), settlement assays were initiated using the larvae remaining in each tank. Specifically, the chambers were opened and 2 groups of 120 larvae per tank ($N = 720$ larvae per treatment) were transferred to new chambers with settlement tiles. The tiles used for settlement had been preconditioned for 9 days in the coral reef tank at the Smithsonian Marine Ecosystems Exhibit at the St. Lucie County Aquarium (Fort Pierce, FL, USA). The tank used for preconditioning of settlement tiles contained a community of organisms typically found on Caribbean coral reefs, including (but not limited to) various species of corals, macroalgae, and crustose coralline algae (CCA). Following preconditioning, the tiles had taken on a pinkish hue, likely indicating colonization by organisms (e.g., CCA) that can induce settlement in corals (Ritson-Williams et al., 2016).

On day 5 at 10am (i.e., 66 h after the beginning of the settlement assays; Fig. 1A–B), settlement was scored by removing the tiles from the chambers and counting the number of recruits attached to the tiles (Fig. 1C). Only fully metamorphosed recruits that were securely attached to the tiles such that they did not become dislodged upon manipulation of the tiles were counted. After counting, 2 groups of 10–20 recruits per tank (N = 60–120 recruits per treatment) were sampled in 500 µL of seawater, and samples were stored at -80°C. Numbers of recruits were insufficient for collection of samples for molecular analyses at this life stage.

##### *Adult experiment and sampling*

The adult experiment was started on the morning of 27 May 2026, which was considered day 1 of the experiment (Fig. 1D–E). For each adult colony (N = 12), 2 of the 8 fragments (see above) were assigned to one tank per treatment (Fig. S1E), with one fragment later used for physiological analyses and the other for molecular analyses (see below). For each pair, the fragment for physiological analyses was first weighed underwater (i.e., buoyant weight; Spencer Davies, 1989), and then both fragments were photographed with a color standard and placed in their assigned tank (Fig. S1E). All fragment pairs were weighed, photographed, and placed in the tanks by 2pm. At 2:30pm, one seawater sample per tank (N = 3 samples per treatment) was collected for later determination of total alkalinity (TA; see below). For these samples, 40 mL of seawater per tank was filtered (0.22 µm) into pre-rinsed 50 mL conical tubes, and the tubes were stored at 4°C.

The remainder of the adult experiment took place in two phases: a heat ramp phase (4 days) and a nightly deoxygenation phase (13 days/12 nights; Fig. 1D–E). During the heat ramp phase (days 2–5), the temperature in the heat and H+H treatment tanks was increased by 1°C each day for the first 3 days, such that these tanks eventually reached a stable set point of

30.5°C (i.e., ambient +3°C), which was then maintained for the remainder of the experiment (Fig. 1D). During the nightly deoxygenation phase (days 6–18), an Apex program was used to deoxygenate the hypoxia and H+H treatment tanks to a target DO level of 2 mg $L^{-1}$ each night from 12am–6am (Fig. 1E). As in the larval experiment, the ambient and heat treatment tanks received bubbling of air as a methodological control, and the Apex was programmed to maintain pH between 7.95–8.15 using $CO_2$ (Fig. S2B). At 7am every 2–5 days (Fig. S3A), measurements were performed on all fragments designated for physiological analyses (N = 12 per treatment) to quantify the maximum dark-adapted quantum efficiency of photosystem II ($F_v/F_m$) of their symbionts using a pulse-amplitude modulated fluorometer (Diving PAM II, Heinz Walz).

On the morning of day 18 after DO in the hypoxia and H+H tanks returned to normoxic levels (Fig. 1D–E), sampling of the adult fragments was performed. Pairs of fragments originating from the same colony in each treatment (Fig. S1E) were selected for sampling. First, both fragments were photographed with a color standard, and the same fragment for which a buoyant weight was measured at the beginning of the experiment was weighed again using the same protocol. Next, the fragment for physiological analyses was placed in a plastic sampling bag, and several tissue clips were taken from the fragment for molecular analyses and preserved in 100% ethanol. These procedures were repeated for all pairs of fragments, with samples regularly transferred to -80°C for storage. All samples were collected and stored by 3:30pm, after which an additional set of seawater samples (N = 3 per treatment) were collected and filtered as described above for later TA analysis. Samples from both experiments were transported from SMS to Boston University for further processing. Coral samples were transported in a cooler with ice packs (Techni Ice) pre-chilled for several days at -80°C, while seawater samples were transported in a cooler with cold packs pre-chilled at 4°C.

##### *Quantification of total alkalinity*

Total alkalinity was determined by Gran titration using a Metrohm 888 Titrando automated titrator and Ecotrode Plus pH probe. The 0.01 M HCl titrant was standardized against certified reference material (CRM) obtained from the laboratory of Andrew Dickson (Scripps Institution of Oceanography, San Diego, CA, USA). Analytical error was estimated to be 0.3% based on replicate measurements (N = 5) of the CRM. A difference in alkalinity between the start and end of the experiment (i.e., alkalinity consumed) was calculated for each tank (Fig. S3B).

##### *Quantification of physiological metrics for larvae and recruits*

Larvae and recruit samples were processed to quantify several physiological metrics according to previously established methods for this species (Glass & Barott, 2025). Briefly, coral tissue in each sample was lysed via addition of 500 µL of a 2x tris-NaCl-EDTA lysis buffer followed by shearing with a 30 G needle. Next, the coral lysate was separated from the symbionts via centrifugation (3000 x *g* for 1 min at 4°C). Protein concentrations of the coral lysates (N = 6 samples per treatment per life stage) were quantified via spectroscopy using a Bradford assay protocol with a bovine serum albumin (BSA) standard curve (0–2000 µg/mL), with standards and samples analyzed in triplicate. Algal symbionts were washed by suspension in 1 mL of 1x phosphate-buffered saline (PBS) followed by centrifugation and resuspension in 200 µL of PBS. An automated cell counter (Countess™ 3, Thermo Fisher Scientific) measured the symbiont density (N = 6 samples per treatment per life stage), with counts performed in duplicate for each sample. Next, the remaining symbionts were again pelleted via centrifugation and the supernatant was replaced with 400 µL of 100% acetone. The samples were mixed well, placed at -80°C for 24 h, mixed again, and placed at -80°C for an additional 24 h. Chlorophyll ($a$ and $c_2$) concentrations were then determined via spectroscopy (N = 6 samples per treatment per life stage), with samples analyzed in triplicate according to previously established methods for coral symbionts (Asner et al., 2024). Protein concentrations were converted to µg per animal, symbiont density to cells per µg protein, and chlorophyll to pg per symbiont cell, with values rounded to maintain appropriate numbers of significant figures.

##### *Quantification of physiological metrics for adults*

Adult fragments were processed to quantify several physiological metrics according to widely used methods for corals. Briefly, a bulk lysate was created for each sample (N = 12 per treatment) by airbrushing using 40 mL of ice-cold PBS. Following centrifugation (3000 x *g* for 5 min), the supernatant (host lysate) was decanted into a new tube, and protein concentrations of the lysates (N = 12 per treatment) were measured using a Bradford assay protocol as described for larvae and recruits (see above). Algal symbionts were resuspended in 10 mL of PBS and symbiont counts (N = 12 per treatment) were performed in duplicate using an automated cell counter as described above. Next, the symbionts were again pelleted via centrifugation and the supernatant was replaced with 8 mL of 100% acetone, followed by quantification of chlorophyll (N = 12 per treatment) after 48 h via spectroscopy as described above. Chlorophyll concentrations were converted to pg per symbiont cell, and protein and symbiont density were normalized to the surface area of each fragment as determined via wax dipping (Veal et al., 2010) with wooden dowels used to generate a standard curve (10–75 $cm^2$). Values were rounded to maintain appropriate numbers of significant figures. Images collected of adult fragments with a color standard (see above) were used to quantify normalized red channel intensity (a proxy for bleaching) as previously described (Hackerott et al., 2025).

##### *Profiling of Symbiodiniaceae and bacterial communities*

Symbiodiniaceae and bacterial communities of larvae (N = 6 samples totaling 180 larvae per treatment) and adults (N = 12 per treatment) were characterized via amplicon sequencing of the ITS2 region of the Symbiodiniaceae ribosomal DNA and V4 region of the bacterial 16S rRNA gene, respectively, according to widely used methods for coral holobionts. Briefly, DNA was extracted from larval samples using an RNAqueous™-Micro kit (Thermo Fisher Scientific) according to the manufacturer’s protocol, and from adult samples using a previously developed protocol based on phenol-chloroform-isoamyl alcohol (25:24:1 v/v) phase separation (Davies et al., 2013). Next, a series of polymerase chain reactions (PCRs) using previously established primers (ITS2 = SYMVAR primers [Hume et al., 2013]; 16S = 515F and 806R primers [Apprill et al., 2015]) amplified and barcoded the target genes (see Table S1 for PCR profiles). One pool per amplicon was created by combining products from all samples in an approximately equimolar ratio, and these pools were then combined in a molar ratio of 1:3 ITS2:16S and sequenced using the MiSeq i100 platform (Illumina) generating 300-bp paired-end reads at the Tufts University Genomics Core Facility.

##### *Gene expression profiling*

Gene expression libraries of pooled larvae (N = 6 libraries per treatment totaling 180 larvae) and adults (N = 4 per tank totaling 12 per treatment) were profiled via a tag-based RNA sequencing protocol (Lohman et al., 2016; Meyer et al., 2011). Briefly, total RNA was extracted using RNAqueous™-Micro (for larvae) or standard kits (Thermo Fisher Scientific), treated with DNase, and sent to the University of Texas at Austin’s Genomic Sequencing and Analysis Facility for library preparation and sequencing using the NovaSeq 6000 platform (Illumina) generating 100-bp single-end reads.

##### *Data processing and statistical analysis*

Raw ITS2 and 16S amplicon sequencing reads were processed as previously described (Glass et al., 2026). Briefly, following demultiplexing, FASTQ files with ITS2 reads were submitted to the *SymPortal* online portal (Hume et al., 2019), while 16S reads were trimmed to remove primer sequences using *cutadapt* v4.1 (Martin, 2011) before the *DADA2* v1.40.0 pipeline (Callahan et al., 2016) conducted further quality control and assignment of taxonomy using the

Silva database (version 138.2; Quast et al., 2013). ITS2 data showed that one adult colony was hosting 100% *Durusdinium* spp. symbionts, so data from this colony were removed from all analyses, resulting in a final sample size of 11 adult colonies (with one fragment from each colony present in each treatment) for all metrics.

Raw RNA sequencing reads were processed according to previously established protocols (Lohman et al., 2016; Meyer et al., 2011) with a few modifications using scripts publicly available at https://github.com/z0on/tag-based_RNAseq. Specifically, reads were first quality-trimmed using *Trim Galore!* v0.6.7 (Krueger, 2015), then mapped to relevant reference genomes using *bowtie 2* v2.5.1 (Langmead & Salzberg, 2012). ITS2 data showed that larvae were dominated by symbionts of ITS2 type A4 (Fig. S4–5), which corresponds to *Symbiodinium linucheae* (LaJeunesse, 2001), while adults were dominated by type B5 (Fig. S4–5), which corresponds to an undescribed *Breviolum* species. Given these algal symbiont associations, data were mapped to concatenated genomes for *P. astreoides* (Wong & Putnam, 2022), *S. linucheae* (González-Pech et al., 2021), and *B. minutum* (Chen et al., 2020), which generated three sets of files containing: 1) reads from both larval and adult samples that uniquely mapped to the *P. astreoides* and not the symbiont genomes; 2) reads from the larval samples uniquely mapping to the *S. linucheae* genome; and 3) reads from the adult samples uniquely mapping to the *B. minutum* genome. Following mapping, reads with a QMAP $\leq 10$ were removed using *SAMtools* v1.12 (Li et al., 2009), and count matrices were created for each set of mapped files using “featureCounts” from *Subread* v2.0.3 (Liao et al., 2013). Mapped reads for adult samples were also used for the identification of single-nucleotide polymorphisms using *ANGSD* v0.935 (Korneliussen et al., 2014) as previously described (Aichelman et al., 2025), and pairwise identity-by-state (IBS) values were generated for all samples. The IBS values were then used to generate a sample tree via hierarchical clustering (“hclust()” function), which indicated the absence of clonal genotypes among the 11 genotypes from which data were analyzed.

All subsequent data analysis and visualization steps were performed in *RStudio* v2026.09.0+174 running *R* v4.6.1 (R Core Team, 2026). For the temperature, DO, and pH data, values were first visually examined to confirm consistency between tanks of the same treatment, then averaged by treatment for plotting. For the physiological metrics measured in larvae and recruits, linear mixed-effects models were built relating each metric to the fixed effect of treatment, with tank as a random effect. Models were confirmed to meet necessary assumptions for parametric statistics (i.e., homogeneity of variance and normality of distribution) by visual inspection of residual plots (generated using the “plot()” function). Next, the significance levels of model terms were determined using analyses of variance (ANOVA) with type II sums of squares, and Tukey’s honest significant difference (HSD) post-hoc tests were used to determine significance levels of pairwise comparisons of estimated marginal means by treatment. A similar approach was used for the physiological data from adults, with the addition of source colony (i.e., genotype) as a second random effect term in each linear model. For the buoyant weight data, percent changes in weight for each fragment were calculated and used as the response variable. For the quantum efficiency ($F_v/F_m$) data, a linear mixed-effects model was built relating $F_v/F_m$ to the interactive fixed effect of treatment and day, with tank, source colony, and fragment as random effects to account for repeated measures being collected from the same fragments; this model was analyzed using an ANOVA with type III sums of squares. For the total alkalinity data, a difference in alkalinity between the start and end of the experiment (i.e., alkalinity consumed) was calculated for each tank, and a linear model was constructed that related the resulting values to the fixed effect of treatment.

For the ITS2 data, the *SymPortal* output files with reads assigned to sequences following minimum entropy decomposition (Hume et al., 2019) were used for further analysis, with analyses performed separately for larvae and adults. The absolute abundances of reads for each sequence were used for principal components analysis (PCA; “prcomp()” function), and differences in communities by treatment were tested using a permutational ANOVA

(PERMANOVA; “adonis2()” function) with a Bray-Curtis dissimilarity matrix and 9999 permutations. These data were also used to calculate a Shannon index (a metric of α-diversity) for each sample, and a linear model/ANOVA/Tukey approach (as described above) was used to test for differences by treatment. Next, the relative abundances of reads for each sequence were grouped by strain (e.g., A4a and A4e grouped as A4) for the creation of bar plots.

For the 16S data, the tables with reads assigned to amplicon sequence variants (ASVs) and corresponding taxonomic information produced via *DADA2* (see above) were used for further separate analyses for larvae and adults. For both datasets, ASVs originating from eukaryotes, chloroplasts, and mitochondria were removed, and then the absolute counts were transformed into relative abundances by sample. Next, the data were filtered to remove ASVs with less than 1% relative abundance in at least 3 (for the larvae) or 4 (for the adults) samples. These numbers were chosen to be equal to half of the larval samples for each treatment (i.e., 6) and the number of samples originating from a given adult genotype (i.e., 4), respectively. The relative abundances were then used for principal coordinates analysis (PCoA), with differences in communities by treatment tested with PERMANOVAs using Bray-Curtis dissimilarity matrices. The absolute abundances were also used to calculate a Shannon index for each sample, and a linear model/ANOVA/Tukey approach (as described above) was used to test for differences in this metric by treatment.

Gene expression data were analyzed separately by life stage (larvae and adults) for both coral and algal symbiont data. First, for the adult coral data, *ComBat-Seq* (Zhang et al., 2020) was used on the raw count data to correct for the effect of genotype. Next, for the coral and symbiont data for both life stages, filtering was performed to remove genes not expressed with at least 0.5 counts per million in at least 3 (for the larvae) or 4 (for the adults) samples, followed by the application of the *DESeq2* algorithm (Love et al., 2014) modeling the effect of treatment and, for the adult data, controlling for the effect of source colony (design = ~ source colony + treatment). Resulting normalized counts were used for additional analyses. PCAs were performed for each dataset using all genes retained following filtering, and PERMANOVAs were used to test for the effect of treatment as described above. Due to the low numbers of total counts for the symbiont data, additional analyses were only performed on the coral data for both life stages. Differentially expressed genes (DEGs) were identified for each treatment contrast, with an adjusted (Benjamini-Hochberg correction) *p*-value cutoff of 0.05 and a log2(fold change) cutoff of 1. Next, a weighted gene correlation network analysis (WGCNA) was performed using all genes following filtering, a soft-thresholding power of 3 (for both datasets, selected using the “pickSoftThreshold()” function), minimum module size of 30 genes, and similarity cutoff of 0.7 for module merging. For all WGCNA modules, differences in eigengene expression between treatments were identified using a linear model/ANOVA/Tukey approach as described above.

DEGs for each treatment contrast and the lists of genes for any WGCNA module with statistically significant differences in mean eigengene expression by treatment were subjected to gene ontology (GO) enrichment analysis. All genes retained following filtering in each dataset were used as the backgrounds against which to calculate GO term enrichment (over-representation test; Benjamini-Hochberg adjusted *p*-value cutoff = 0.05), and GO terms were assigned to genes using the *eggNOG-mapper* v3.0.0-beta6 (Cantalapiedra et al., 2021; Hernández-Plaza et al., 2026) online tool with default settings applied to the protein sequences predicted from the *P. astreoides* genome (Wong & Putnam, 2022). Additional *R* packages used included *lme4* v2.0.6 (Bates et al., 2015), *emmeans* v2.0.4 (Lenth et al., 2023), *ggplot2* v4.0.3 (Wickham, 2016), *vegan* v2.7.6 (Dixon, 2003), *phyloseq* v1.56.0 (McMurdie & Holmes, 2013), *edgeR* v4.10.5 (Robinson et al., 2010), *clusterProfiler* v4.20.0 (Wu et al., 2021), *WGCNA* v1.74 (Langfelder & Horvath, 2008), and *lubridate* v1.9.5 (Grolemund & Wickham, 2011). Sequencing data were deposited in the National Center for Biotechnology Information’s Short Read Archive under BioProject ID PRJNA1549849, and all other data and code were deposited in a public Dryad repository (Glass & Davies, 2026).

### Supplementary results

#### *Transcriptomes indicated that larvae were most strongly impacted by hypoxia alone, whereas adults were most affected by heat regardless of oxygen levels*

RNA sequencing resulted in final mean (± SD) read counts of 544038 ± 238719 reads per sample uniquely mapping to the *P. astreoides* genome, and 33235 ± 24196 reads per sample uniquely mapping to the *S. linucheae* and *B. minutum* genomes (Additional file 1). For both the larvae and adults, treatment significantly influenced gene expression profiles for the coral animals (PERMANOVA $F = 2.537$ and 3.631, respectively, and $p < 0.001$ for both; Fig. 5) but not their symbionts ($F = 1.017$ and 1.587, $p = 0.300$ and 0.123, respectively; Fig. S8).

For larvae, hypoxia had the largest effect on overall gene expression compared to ambient conditions, as evidenced by the complete separation between these groups in PCA space (36071 genes; PC1 = 12 variance, PC2 = 7% variance; Fig. 5A). Similarly, the largest number of DEGs in this dataset were identified between larvae exposed to ambient conditions versus hypoxia (237 genes displaying significantly higher expression for ambient vs. 67 genes for hypoxia; Fig. 5C). Genes displaying significantly higher expression in larvae exposed to ambient conditions included several genes involved in the regulation of development and gene expression, including a *HOX* gene and a presumed ortholog of the gene *KDM6A*, which is predicted to encode a histone-modifying enzyme (Fig. 5C). By contrast, genes displaying significantly higher expression in larvae from the hypoxia group versus the ambient group included several genes related to metabolism and ciliary function. These included presumed orthologs of the gene *TADH*, which is predicted to encode an opine dehydrogenase, and *STMND1*, a gene involved in regulating ciliary length and function (Deng et al., 2024) (Fig. 5C).

Far fewer DEGs were identified when comparing larvae exposed to heat or hypoxia alone versus H+H (8 and 20 genes, respectively; Fig. 5E,G). No genes were identified with higher expression under heat versus H+H, while those having higher expression under H+H versus heat included *TADH* (also higher in hypoxia vs. ambient, see above) and a predicted ortholog of *FKBP14*, which is involved in protein folding and morphogenesis (van de Hoef et al., 2013) (Fig. 5E). Genes showing higher expression in hypoxia versus H+H included presumed orthologs of several genes involved in the intracellular (re)cycling of amino acids and other metabolites, including *BHMT* and *PXDN* (Fig. 5G). By contrast, most genes with significantly higher expression in larvae from the H+H group versus the hypoxia group had functions in protein folding and mitochondrial function (e.g., *RPT2*, *CALU*, and *COX7*; Fig. 5G).

In contrast to larvae, in which hypoxia alone had the largest effect on overall gene expression, the transcriptomic profiles of the adult corals were most strongly impacted by heat with or without the addition of hypoxia (Fig. 5B). For example, in PCA space (34319 genes; PC1 = 9% variance, PC2 = 5% variance), points separated along PC1 depending on whether the corresponding samples came from animals exposed to heat or ambient temperatures (Fig. 5B). Furthermore, the largest number of DEGs for any treatment contrast resulted from comparing adults exposed to ambient conditions versus heat alone (810 genes with higher expression in corals exposed to ambient conditions and 405 genes with higher expression in those exposed to heat; Fig. 5D). Genes with higher expression in corals exposed to ambient conditions versus heat included genes with functions in mitochondrial metabolism (e.g., *OCTN2*), calcification (e.g., a carbonic anhydrase), and symbiotic nutrient exchange (e.g., *RHBG*; Fig. 5D). By contrast, genes with significantly higher expression in corals from the heat treatment group versus the ambient group included metabolic regulation of cell growth (e.g., *TOR*), protein folding (e.g., *CALU*), and innate immunity (e.g., *C3*; Fig. 5D).

Few genes were identified that showed differential expression between adults exposed to heat alone versus H+H (7 genes; Fig. 5F). The only gene with significantly higher expression in adults exposed to heat versus those exposed to H+H was the muscle-associated gene *CNMD* (Fig. 5F), while genes with higher expression in adults exposed to H+H versus heat included multiple presumed orthologs of genes involved in cellular responses to hypoxia and oxidative stress (e.g., *CTHRC1* and *PXDN*; Fig. 5F). Interestingly, a substantial number of genes showed differential expression between adults exposed to hypoxia alone versus H+H (95 genes with higher expression in adults exposed to hypoxia vs. 115 with higher expression in those exposed to H+H; Fig. 5H). Genes with higher expression in adults exposed to hypoxia alone versus H+H included orthologs of genes involved in water transport (e.g., *AQP3*) and calcification (e.g., *VTG1*; Fig. 5H). By contrast, genes with higher expression in adults exposed to H+H versus hypoxia included those involved in the cellular heat stress response (e.g., *HSP70*), detoxification (e.g., *CYP450*), and innate immunity (e.g., *TNFR*; Fig. 5H).

##### *Network analyses contextualized physiological outcomes and implicated cilia in the response to combined heat and hypoxia for both larvae and adults*

For the larvae, WGCNA identified 30 modules of coexpressed genes ranging in size from 219–9139 genes, with several of these modules displaying statistically significant differences in mean eigengene expression by treatment. For example, the dark turquoise module (621 genes) showed significantly higher eigengene expression in larvae exposed to ambient conditions versus heat ($t = 3.299$, $p = 0.017$; Fig. 6A). Interestingly, the repressive effect of heat on the expression of genes in the dark turquoise module was reversed (i.e., antagonism) by the addition of hypoxia, with no significant difference in eigengene expression between larvae exposed to ambient conditions versus H+H ($t = -0.053$, $p = 1$; Fig. 6A). The genes in the dark turquoise module contributed to the significant enrichment of 49 GO terms, among which representative terms included “translation” (45 genes, $z = 24.909$, $p < 0.001$) and “detection of bacterium” (14 genes, $z = 4.681$, $p = 0.001$; Fig. 6A). Interestingly, the pale turquoise module (1406 genes) displayed significantly higher eigengene expression in larvae exposed to H+H compared to those in all other treatments ($t = -3.305$, $-3.399$, and $-2.812$, $p = 0.017$, $0.014$, and $0.049$, for ambient, heat, and hypoxia, respectively; Fig. 6B). The genes in the pale turquoise module contributed to the significant enrichment of 19 GO terms, which were all related to cilia and included “cilium movement” (40 genes, $z = 8.916$, $p < 0.001$) and “cilium-dependent cell motility” (16 genes, $z = 6.190$, $p < 0.001$; Fig. 6B).

For the adults, WGCNA identified 30 modules of coexpressed genes ranging in size from 104–13278 genes. The blue module (4203 genes) displayed significantly higher eigengene expression in adults in the heat and H+H treatment groups compared to those in the ambient and hypoxia groups ($p < 0.01$ for all comparisons; Fig. 6C). The genes in the blue module contributed to the enrichment of 234 GO terms, most of which were related to immunity, the unfolded protein response, and processes regulating cell numbers and metabolism (e.g., mitosis and autophagy). As representative examples, GO terms associated with the blue module included “macroautophagy” (45 genes, $z = 4.641$, $p = 0.002$), “ER unfolded protein response” (35 genes, $z = 4.434$, $p = 0.005$), and “complement activation” (42 genes, $z = 3.856$, $p = 0.016$; Fig. 6C). Interestingly, the dark magenta module (124 genes) in the adult dataset was similar to the pale turquoise module identified in the larval dataset, with the dark magenta module showing significantly higher eigengene expression in adults from the H+H treatment group compared to those from the ambient group ($t = -2.853$, $p = 0.037$; Fig. 6D). Further, as with the pale turquoise module for the larvae, the genes in the dark magenta module contributed to the enrichment of GO terms related to cilia (79 terms), including “cilium movement” (23 genes, $z = -19.505$, $p < 0.001$) and “cilium-dependent cell motility” (6 genes, $z = 8.241$, $p < 0.001$; Fig. 6D).

Lastly, the turquoise module (13278 genes) had significantly higher eigengene expression in adults from the ambient and hypoxia treatment groups versus those in the heat and H+H groups ($p < 0.05$ for all comparisons; Fig. 6E). The genes in the turquoise module contributed to the significant enrichment of 61 GO terms, many of which were related to cellular metabolism and processes regulating cell numbers (e.g., DNA replication and mitosis). Among these GO terms, representative examples included “DNA replication” (108 genes, $z = 5.013$, $p = 0.002$), “ribosome biogenesis” (50 genes, $z = 4.125$, $p = 0.016$), and “glutathione catabolic process” (34 genes, $z = 3.625$, $p = 0.047$; Fig. 6E).

### Supplementary tables

**Table S1. Polymerase chain reaction (PCR) profiles.**

| Amplicon | PCR | Profile |
| --- | --- | --- |
| 16S rRNA gene | First amplification | Repeat 30x:<br>95°C for 40 sec<br>58°C for 2 min<br>72°C for 1 min<br>Repeat 1x:<br>72°C for 7 min |
| ITS2 ribosomal DNA | First amplification | Repeat 26x:<br>95°C for 40 sec<br>59°C for 2 min<br>72°C for 1 min<br>Repeat 1x:<br>72°C for 7 min |
| 16S and ITS2 | Barcoding | Repeat 5x:<br>95°C for 40 sec<br>59°C for 2 min<br>72°C for 1 min<br>Repeat 1x:<br>72°C for 7 min |

**Table S2. Means for larval and recruit physiology metrics by life stage and treatment.**

| Life stage | Metric (unit) | Treatment | Mean ± standard error |
| --- | --- | --- | --- |
| Larva | Protein (µg per animal) | Ambient<br>Heat<br>Hypoxia<br>H+H | 10.8 ± 0.862<br>10.522 ± 0.509<br>10.657 ± 0.372<br>10.924 ± 1.042 |
| Larva | Symbiont density (cells per µg protein) | Ambient<br>Heat<br>Hypoxia<br>H+H | 683 ± 74<br>674 ± 39<br>719 ± 85<br>791 ± 59 |
| Larva | Chlorophyll $a$ + $c_2$ (pg per symbiont cell) | Ambient<br>Heat<br>Hypoxia<br>H+H | 10.229 ± 0.698<br>9.876 ± 0.667<br>9.293 ± 0.606<br>9.321 ± 0.829 |
| Recruit | Protein (µg per animal) | Ambient<br>Heat<br>Hypoxia<br>H+H | 13.723 ± 1.114<br>13.113 ± 1.058<br>8.976 ± 0.884<br>13.752 ± 0.967 |
| Recruit | Symbiont density (cells per µg protein) | Ambient<br>Heat<br>Hypoxia | 1201 ± 29<br>798 ± 70<br>886 ± 64 |

| | | | |
|---|---|---|---|
| | | H+H | 846 ± 43 |
| Recruit | Chlorophyll $a$ + $c_2$ (pg per symbiont cell) | Ambient<br>Heat<br>Hypoxia<br>H+H | 6.824 ± 0.197<br>10.243 ± 0.439<br>11.931 ± 1.143<br>9.409 ± 0.686 |

**Table S3. Means for adult physiology metrics by treatment.**

| Metric (unit) | Treatment | Mean ± standard error |
|---|---|---|
| $F_v/F_m$ on day 18 | Ambient<br>Heat<br>Hypoxia<br>H+H | 0.366 ± 0.045<br>0.308 ± 0.043<br>0.377 ± 0.040<br>0.333 ± 0.038 |
| Symbiont density (cells per $cm^2$ surface area) | Ambient<br>Heat<br>Hypoxia<br>H+H | 698 ± 53<br>560 ± 31<br>703 ± 54<br>485 ± 37 |
| Normalized red channel intensity | Ambient<br>Heat<br>Hypoxia<br>H+H | 0.408 ± 0.017<br>0.478 ± 0.021<br>0.430 ± 0.017<br>0.506 ± 0.013 |
| Chlorophyll $a$ + $c_2$ (pg per | Ambient | 1.924 ± 0.137 |

| | | |
|---|---|---|
| symbiont cell) | Heat<br>Hypoxia<br>H+H | 3.534 ± 0.268<br>2.373 ± 0.182<br>3.455 ± 0.231 |
| Protein (µg per $cm^2$ surface area) | Ambient<br>Heat<br>Hypoxia<br>H+H | 73 ± 5<br>92 ± 4<br>79 ± 4<br>76 ± 5 |
| Buoyant weight (percent change) | Ambient<br>Heat<br>Hypoxia<br>H+H | 0.71 ± 0.15<br>0.25 ± 0.05<br>0.46 ± 0.12<br>0.19 ± 0.09 |

**Table S4. Means for Shannon indices by community type, life stage, and treatment**

| Community type | Life stage | Treatment | Mean ± standard error |
|---|---|---|---|
| Symbiodiniaceae (ITS2) | Larva | Ambient<br>Heat<br>Hypoxia<br>H+H | 1.58 ± 0.08<br>1.35 ± 0.03<br>1.51 + 0.11<br>1.58 ± 0.10 |
| Symbiodiniaceae (ITS2) | Adult | Ambient<br>Heat | 1.49 ± 0.05<br>1.54 ± 0.03 |

| | | | |
|---|---|---|---|
| | | Hypoxia<br>H+H | 1.56 ± 0.03<br>1.63 ± 0.07 |
| Bacterial microbiome (16S) | Larva | Ambient<br>Heat<br>Hypoxia<br>H+H | 2.95 ± 0.05<br>2.35 ± 0.08<br>2.64 ± 0.24<br>2.74 ± 0.08 |
| Bacterial microbiome (16S) | Adult | Ambient<br>Heat<br>Hypoxia<br>H+H | 3.83 ± 0.26<br>3.63 ± 0.29<br>3.62 ± 0.23<br>3.52 ± 0.35 |

#### Supplementary figures and figure legends

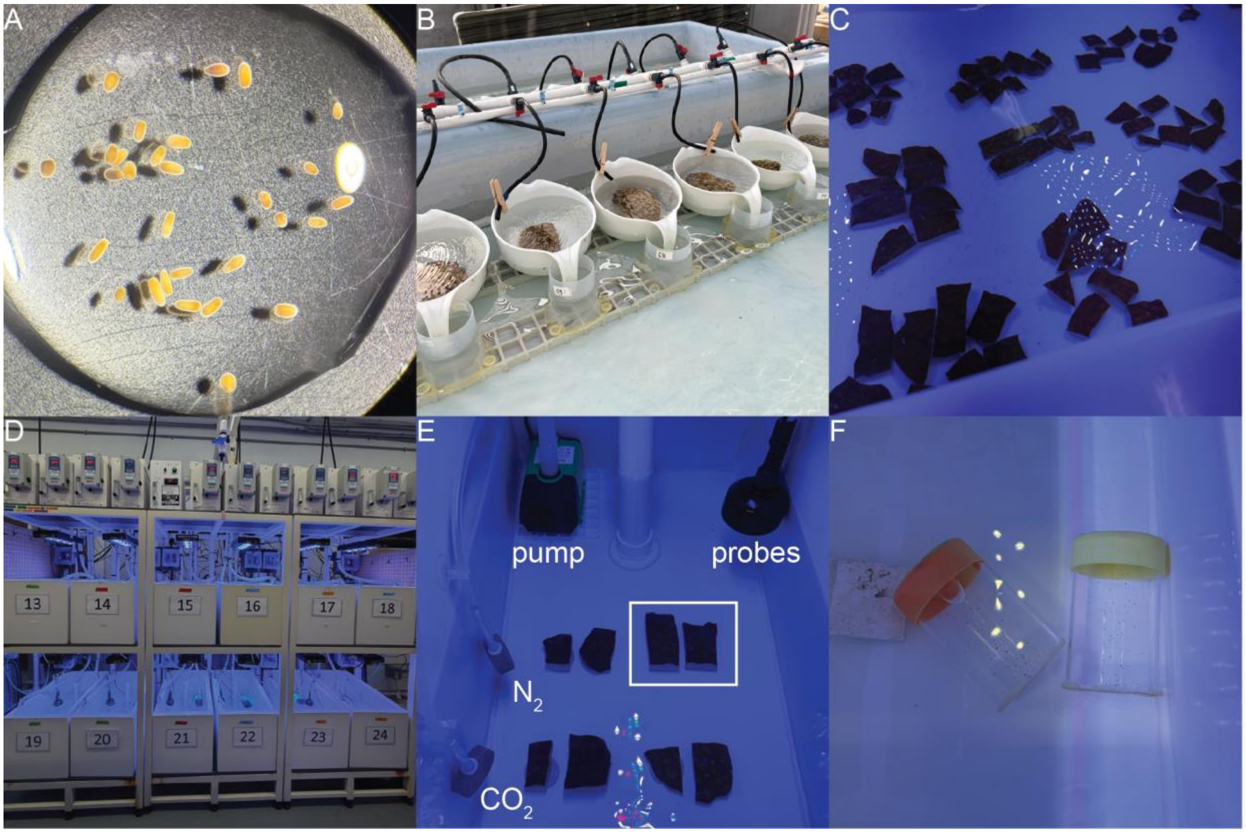


**Figure S1. Experimental animals, larval collection setup, and mesocosm system setup.** A) Larvae of *Porites asteroides* in a drop of seawater under a dissecting microscope. B) Adult *P. astreoides* colonies set up for overnight collection of larvae. C) Adult *P. astreoides* in the recovery tank following separation into 8 fragments per colony, of which 2 fragments were later assigned to each experimental treatment group (see panel E). D) Mesocosm tanks with their individual heater-cooler units (top). E) Representative setup for tanks in the hypoxia and combined heat and hypoxia (H+H) treatment groups. Tanks in the ambient and heat treatment groups were similar, with only one airstone through which the tanks received bubbling of ambient air rather than $N_2$ or $CO_2$. Rectangle indicates a pair of fragments originating from the same source colony (i.e., genotype); for each pair, one fragment was designated for later molecular analyses, while the other was for physiological analyses. F) Chambers with mesh ends used to contain larvae during the experiment. See the methods for additional details.

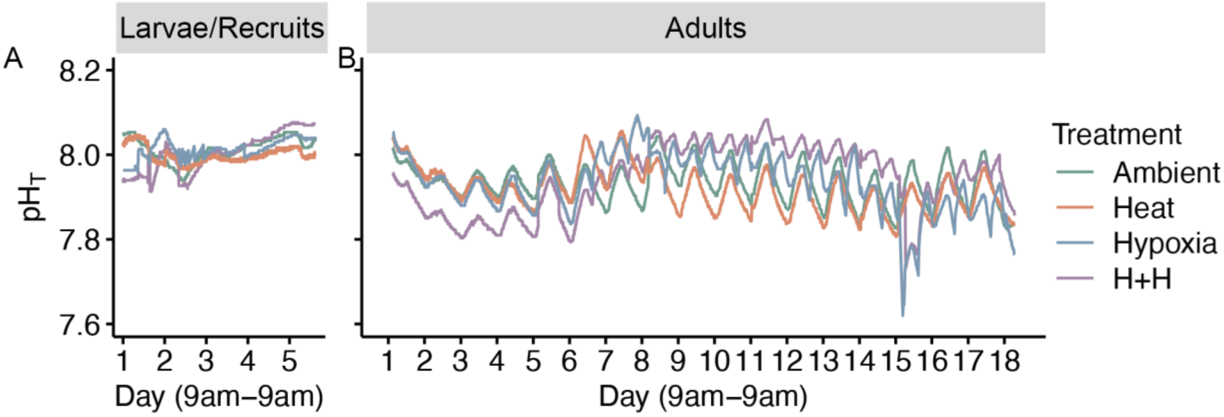


**Figure S2. Total pH conditions by treatment.** A–B) Total pH ($pH_T$) in the experimental tanks for each experiment, colored by treatment. Measurements were collected every 1 min for the experiment involving larvae and recruits, and every 15 min for the experiment involving adults; values were averaged across tanks for each treatment (N = 3 tanks per treatment) for plotting. The y-axis title in panel A and legend apply to both panels (H+H = combined heat and hypoxia).

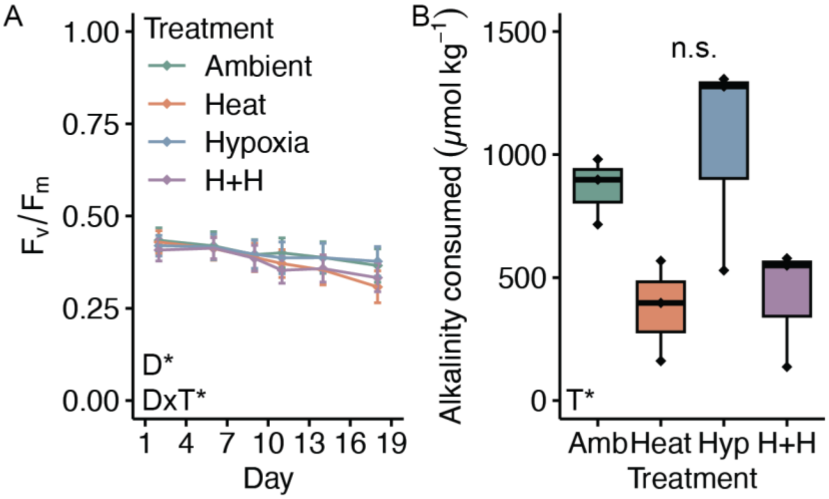


**Figure S3. Adult quantum efficiency over time and total alkalinity consumed by treatment.** A) Dark-adapted quantum efficiency of photosystem II ($F_v/F_m$) for adult colonies (N = 11 per treatment) over time. Points with error bars represent means ± standard errors, colored by treatment (H+H = combined heat and hypoxia). Inset text indicates the significance (*) of day (D) and the interaction between day and treatment (DxT) in an associated analysis of variance.

B) Total alkalinity (µmol per kg) consumed over the course of the adult experiment in each tank (points) by treatment. Boxplots indicate medians with interquartile ranges and non-outlier minima/maxima. Inset text indicates the significance (*) of treatment (T) in an associated analysis of variance, although all pairwise comparisons of estimated marginal means between treatments were not significant (n.s.).

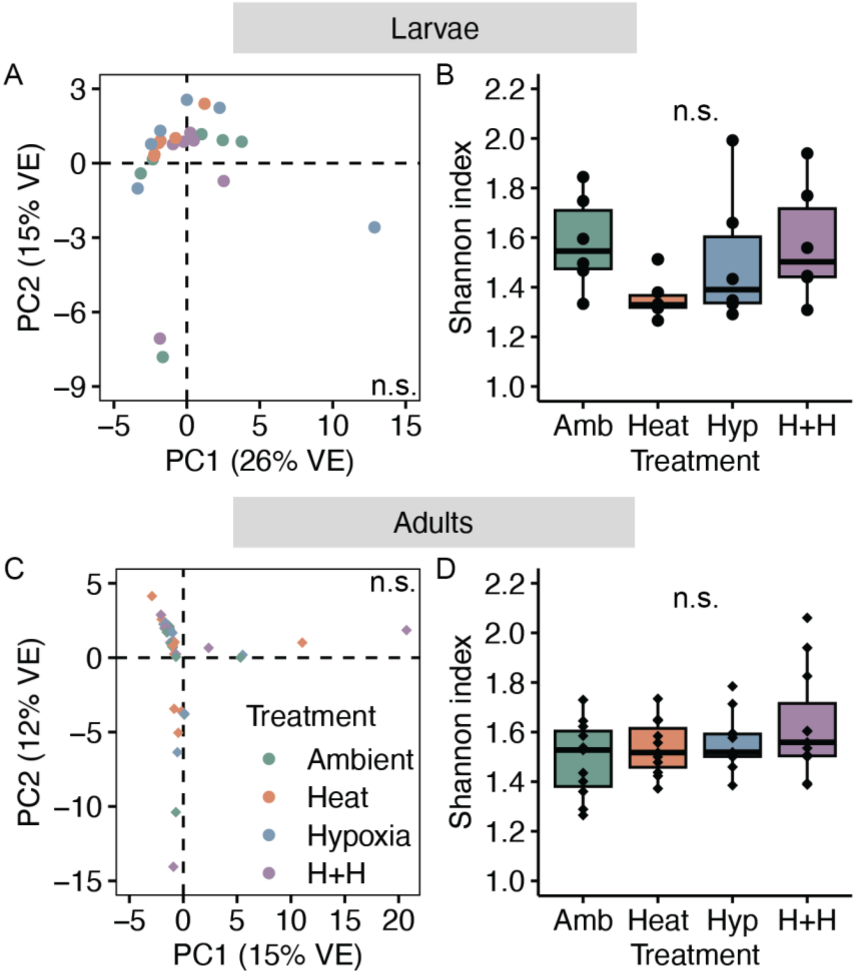


**Figure S4. Symbiodiniaceae community profiles and α-diversity for larvae and adults by treatment.** A) Principal components analysis (PCA) of Symbiodiniaceae communities for larvae (N = 6 groups totaling 160 larvae per treatment). B) Shannon index of Symbiodiniaceae communities for groups of larvae (points; N = 6 groups totaling 180 larvae per treatment) by treatment (Amb = ambient, Heat = heat, Hyp = hypoxia, H+H = combined heat and hypoxia). C) PCA of Symbiodiniaceae communities for adults (N = 11 per treatment). D) Shannon index of Symbiodiniaceae communities for adults (N = 11 per treatment) by treatment. For panels A and C, axes titles indicate the variance explained (VE) by PC1 and PC2, and inset text indicates that treatment was not significant (n.s.) in associated permutational analyses of variance. Boxplots indicate medians with interquartile ranges and non-outlier minima/maxima. The legend in panel C applies to panel A.

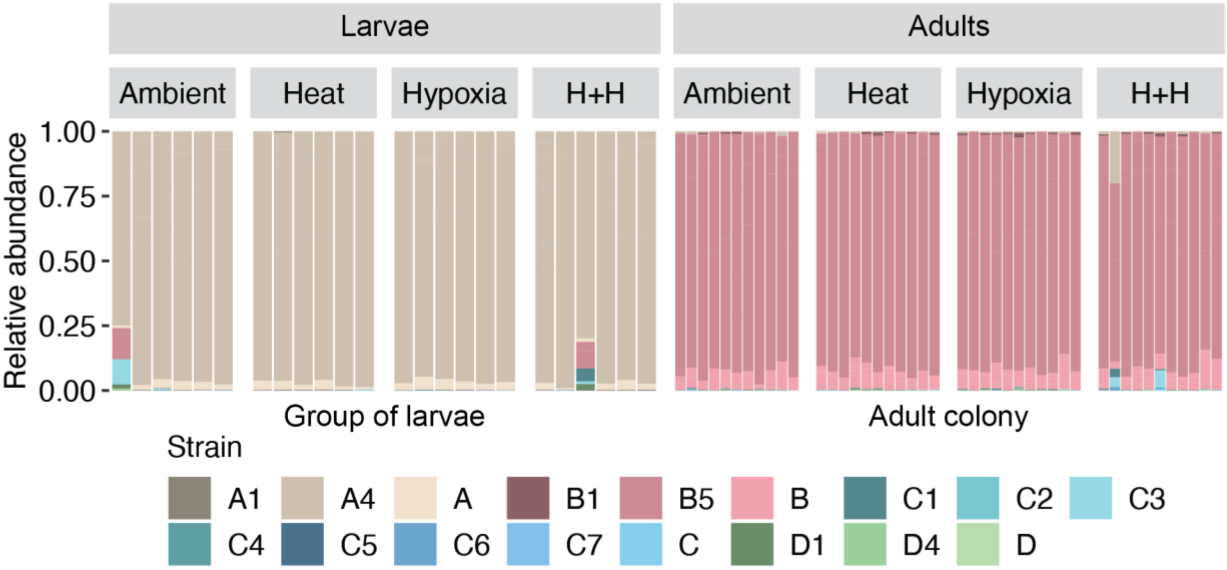


**Figure S5. Relative abundances of Symbiodiniaceae strains for larvae and adults by treatment.** Relative abundances of Symbiodiniaceae strains (colors) for groups of larvae (bars; N = 6 groups totaling 180 larvae per treatment) and adults (bars; N = 11 per treatment) by treatment (H+H = combined heat and hypoxia). For the adult data, bars are ordered within each treatment by the source colony (i.e., genotype) from which fragments in each treatment group originated.

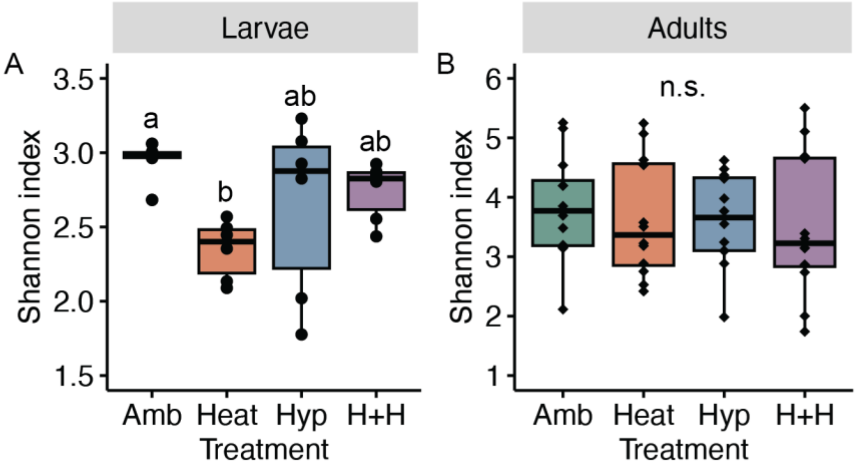


**Figure S6. Bacterial microbiome α-diversity for larvae and adults by treatment.** A–B) Shannon index for bacterial microbiomes of larvae (N = 6 groups totaling 180 larvae per treatment) and adults (N = 11 per treatment) by treatment (Amb = ambient, Heat = heat, Hyp = hypoxia, H+H = combined heat and hypoxia). Boxplots indicate medians with interquartile ranges and non-outlier minima/maxima. In panel A, lowercase letters indicate significance of pairwise comparisons of estimated marginal means between treatments in compact letter display format. In panel B, inset text indicates that treatment was not significant (n.s.).

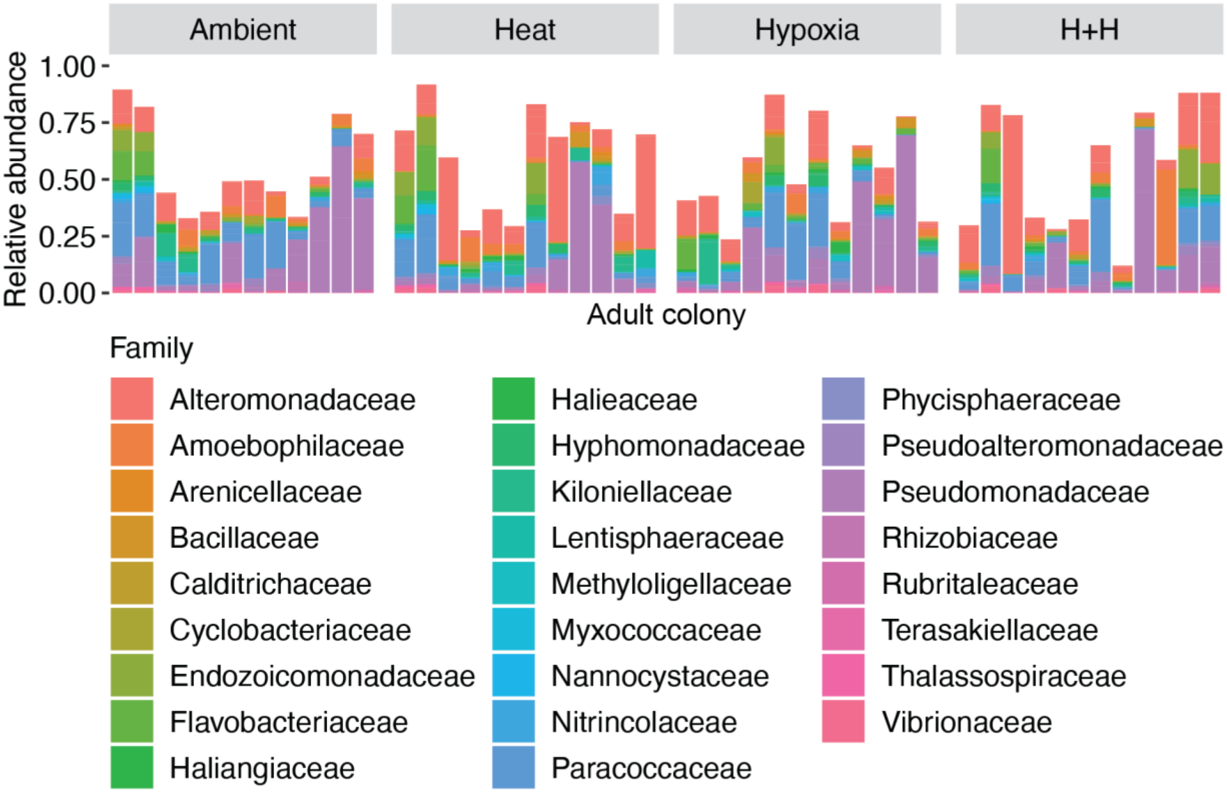


**Figure S7. Relative abundances of bacterial families for adults by treatment.** Relative abundances of bacterial families for adults (bars; N = 11 per treatment) by treatment (H+H = combined heat and hypoxia). Bars are ordered within each treatment by the source colony (i.e., genotype) from which fragments in each treatment group originated. Abundances do not total to 1 due to prior filtering of low-abundance families.

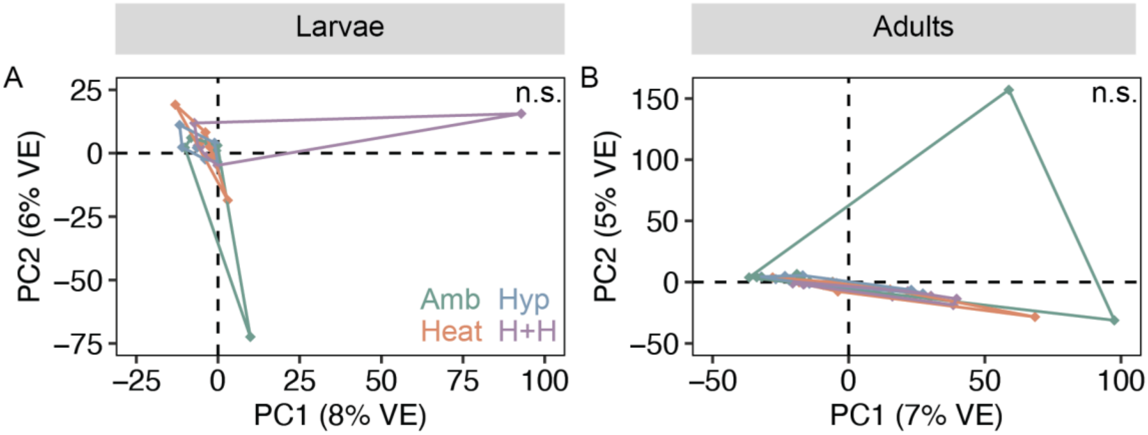

**Figure S8. Symbiodiniaceae gene expression profiles for adults and larvae by treatment.** A–B) Principal components analyses (PCAs) for Symbiodiniaceae in larvae (N = 6 groups totaling 180 larvae per treatment) and adults (N = 11 per treatment), colored by treatment (Amb = ambient, Heat = heat, Hyp = hypoxia, H+H = combined heat and hypoxia). Points representing samples from the same treatment are connected by convex hulls. Inset text indicates that treatment was not significant (n.s.) in associated permutational analyses of variance. The legend in panel A applies to B.
